# A cortico-subcortical architecture for human speech: how the claustrum operates as a force-invariant temporal clock

**DOI:** 10.64898/2026.12.27.776954

**Authors:** Manfred Pützer, Jean Richard Moringlane, Wolfgang Reith, Christoph M. Krick

## Abstract

Translating dynamic gestural scores into motor actions requires millisecond coordination, yet whether subcortical gating principles extend to human speech remains elusive. Integrating instrumental phonetics with functional MRI and parametric ANCOVA, we demonstrate that subtracting motor execution effort vectors unmasks a resilient bilateral inferior frontal gyrus/frontal operculum (IFG/fOp) planning residue anchored within Brodmann areas 44/45. Subcortically, categorical contrasts map gestural complexity across the putamen–claustrum–insula (PCI) nexus, while multi-tiered covariance modeling reveals a segregated, dual-state computational role within the claustrum. Neutralizing temporal parameters triggers complete functional dissolution within a focal periclaustral ROI, whereas factoring out biomechanical force variance across a comprehensive periclaustral ROI erases motor monitoring to unmask a force-invariant temporal clock residue in the right dorsal claustrum ribbon for glottal– supraglottal synchronization. This functional dissociation models apraxia of speech as an interface transmission failure and dysarthria as downstream neuromotor scaling errors, providing a quantitative blueprint for biomimetic speech neuroprosthetics.

## Introduction

Orchestrating speech musculature with millisecond precision remains a fundamental mystery in systems neuroscience. Articulatory Phonology (AP) conceptualizes speech units not as static acoustic targets, but as dynamic gestures—tract variables regulating the vocal tract via damped harmonic oscillators^1,2^. However, while AP provides an elegant mathematical account of surface phonetics, the subcortical network responsible for temporal gestural assembly remains heavily underspecified.

To address this gap, contemporary neurocomputational models, such as the Gradient Order DIVA (GODIVA) framework, provide neuroanatomical mapping^3,4^. This architecture localizes abstract phonological item buffering within content plan and choice cells inside the inferior frontal sulcus (IFS) utilizing a competitive queuing mechanism, while structural timing frames are assembled by frame plan and choice cells in the pre-supplementary motor area (pre-SMA)^3,4^. Phonological selection is mediated by a basal ganglia-thalamocortical planning loop—specifically via caudate projection neurons, the internal globus pallidus, and ventral anterior thalamic targets acting as a competitive gating circuit within the left IFS, which subsequently projects these selections onto the feedforward speech sound map within the frontal operculum and ventral premotor cortex (vPMC)^3,5^.

Conversely, the programmatic execution and overt motor release of these assembled plans require a distinct motor loop operating through the putamen, the supplementary motor area (SMA-proper), and the ventrolateral thalamus^3^. While GODIVA explicitly delegates downstream kinematic execution to the core DIVA model, the biological plausibility of this cortical-articulatory interface remains problematic. Specifically, GODIVA’s sequential read-out relies on discrete, winner-take-all selections that lack any intrinsic mechanism for real-time, millisecond-level kinematic coordination. Top-down cortical feedback loops, heavily constrained by long-range axonal propagation delays, lack the local computational density required to resolve instantaneous phase-locking of independent articulators, highlighting the need for a dedicated subcortical gating mechanism^6,7^.

Consistent with this architecture, classical models propose that the perisylvian network acts as a high-level coordinator translating linguistic sequences into a categorical gestural score^8–10^. However, how this static, choice-layer blueprint transforms into continuous, time-critical dynamics for actual articulation remains fundamentally unexplained.

To resolve this functional hierarchy, we implemented a multimodal approach designed to transform neuroimaging voxels into dynamic indicators of peripheral variance, unifying cortical inferior frontal gyrus/frontal operculum (IFG/fOp) network models encoding categorical complexity and parametric effort^11^ with evidence for subcortical complexity processing across the putamen–claustrum–insula (PCI) nexus^12^. We evaluate the transition from initial assembly to active motor execution across independent phase-specific and parameter-specific pipelines. Crucially, this design is structured to target the subcortical preparatory framework within categorical planning datasets, while evaluating active production datasets via both categorical subtractions and multivariate ANCOVA modeling. By factoring out continuous peripheral variance within the production matrix, this architecture is designed to test for scale-dependent functional dissolutions under temporal neutralization versus force-invariant focal residues in the claustrum, evaluating two independent hypotheses.

First, the cortical IFG/fOp network serves as a site of strict functional invariance, predicting that extracting motor execution effort unmasks both a left-lateralized linguistic planning core anchored within the ventral portion of Brodmann area 44 (pars opercularis) at the transition to the frontal operculum (fOp) and a symmetrically balanced bilateral planning residue across homologous left and right IFG nodes^11^.

Second, translating the claustrum’s role in cross-modal alignment and attentional gating from general models^13,14^ into speech motor control, we hypothesize a specialized, dual-state computational role for this subcortical structure. We predict a parametric distinction between temporal-chronometric monitoring and biomechanical force scaling within the claustrum. Specifically, we test whether neutralizing explicit timing parameters—globally coordinated by subcortical-cortical timing networks^7,15^— triggers a total functional dissolution confined entirely within a focal periclaustral ROI. Conversely, we test whether extracting phonatory and articulatory force variance systematically eliminates fluid monitoring activation across the adjacent subcortical compartments to unmask a highly resilient, force-invariant temporal clock residue in the right dorsal claustrum ribbon that robustly survives rigorous subcortical network correction across the comprehensive periclaustral ROI. This resilient dorsal residue is predicted to serve as a chronometric pacemaker gate dedicated to synchronizing glottal and supraglottal articulatory demands. This prediction is anatomically constrained by topographic structural gradients observed in murine claustral projection patterns¹⁶.

Crucially, aiming to map these normative boundaries of preserved planning zones versus time-contingent gates, this framework is designed to establish a rigid neurocomputational baseline for predictive pathophysiological simulations. Rather than drawing direct empirical claims from clinical cohorts, this architecture is mathematically optimized via established computational speech frameworks^4,5^ to evaluate whether discrete subcortical circuit failures can theoretically account for the symptomatic divergence observed between central speech motor disorders such as apraxia of speech—as an interface transmission blockade—and dysarthria—as a downstream neuromotor scaling error^17^, offering a novel mechanistic model for next-generation biomimetic speech neuroprosthetics.

## Results

### Neural spatio-temporal architecture

Integrating cortical categorical contrasts (Fig. 1a,b) with subcortical phase-specific contrasts (Fig. 2a,b) revealed a hierarchical spatio-temporal division of labor across the speech motor network. Within the IFG/fOp network, categorical contrasts derived from the production datasets—reconceptualized here as the underlying structural planning architecture—isolated a left-lateralized linguistic planning core scaling with gestural complexity from [na] > [ta] to [na] > [da] (Fig. 1a) alongside a symmetrical, interhemispherically balanced bilateral planning residue for the unconditioned plosive contrast [ta] > [da] (Fig. 1b). Subcortically, categorical contrasts across task phases revealed a marked reconfiguration during the transition from silent preparation to active execution (Fig. 2a,b). Specifically, during the silent planning phase, processing the categorical complexity contrast ([ta] > [da]) exclusively within the planning datasets isolated a massive, cohesive, left-hemisphere-dominant 358-voxel subcortical activation framework across the extended PCI nexus (Fig. 2a; Supplementary Fig. S5). Upon speech initiation, processing the identical categorical contrast ([ta] > [da]) within the production datasets revealed a pronounced spatio-temporal reconfiguration, characterized by a conjoined 25-voxel cluster in the right hemisphere, spanning the right anterior insular cortex (MNI [38, 6, 0], *z* = 3.08) and the adjacent right ventral claustrum (MNI [34, 10, –4], *z* = 2.88), balanced in the left hemisphere by a discrete motor node within the left posterior putamen (MNI [–34, –14, –2], *z* = 2.82, *k* = 7; Fig. 2b; Supplementary Figs. S6 and S7).

**Figure 1.**
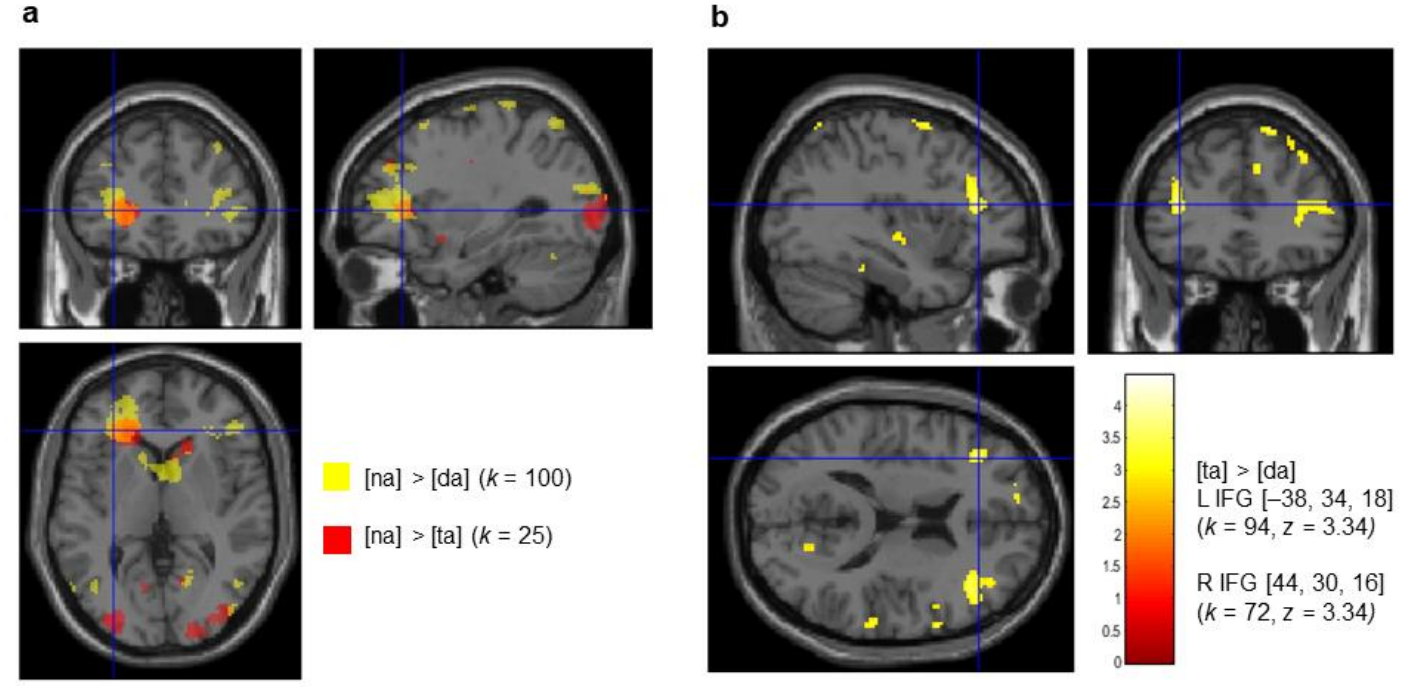
Cortical planning architecture within the bilateral IFG/fOp network. **a** Spatial convergence of categorical planning peaks. Structural alignment for [na] > [da] (yellow; *k* = 100) and [na] > [ta] (red; *k* = 25) isolates the invariant cortical blueprint nesting at a single left-hemispheric coordinate (MNI [–30, 34, 4]; *z* = 4.39 and *z* = 4.07) segregated from parametric execution effort profiles, mapping precisely onto the ventral portion of Brodmann area 44 at the transition to the frontal operculum (fOp). **b** Symmetrical interhemispherically balanced categorical programming. The planning residue for the unconditioned plosive [ta] > [da] contrast unmasks equivalent statistical magnitudes (*z* = 3.34) across symmetrically balanced nodes within the left (L IFG; MNI [–38, 34, 18]; *k* = 94) and right (R IFG; MNI [44, 30, 16]; *k* = 72) inferior frontal gyrus supervisor channels, independent of downstream execution force. All maps thresholded at *t* = 2.70 (df = 42; *p_unc_* < 0.005; extent threshold *k* = 5 voxels). Neurological convention (left = left). See also Table 1a

**Figure 2.**
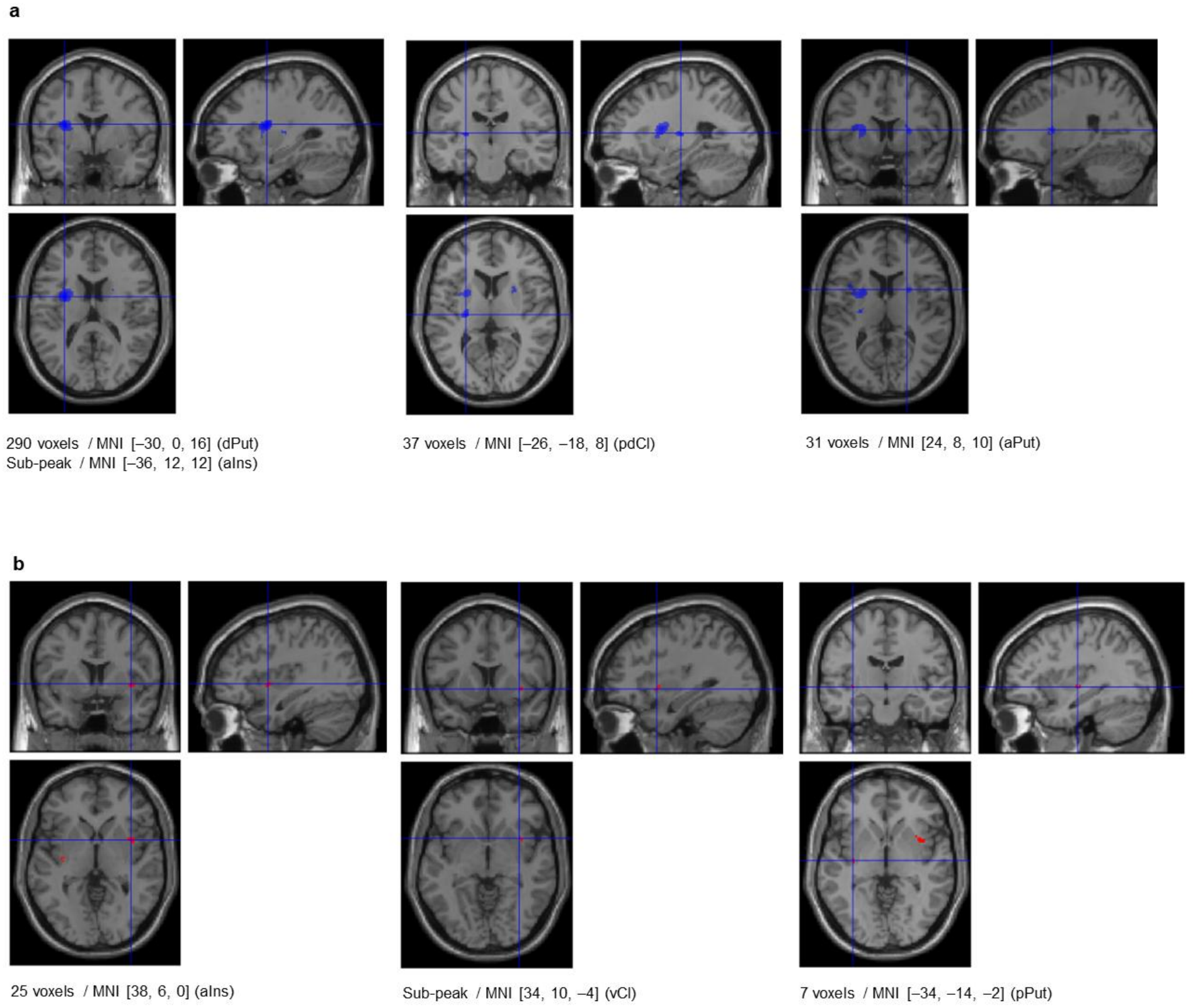
Spatio-temporal reconfiguration of speech coordination channels. Topographical migration of active speech control nodes from the left-hemisphere-dominant subcortical assembly complex during silent preparation to the right-hemispheric execution matrix during active production. **a** Silent preparation anchors within an integrated 358-voxel framework spanning the left dorsal putamen (dPut) and co-aligned left anterior insula (aIns; 290 voxels; MNI [–30, 0, 16]; *z* = 5.19; MNI [–36, 12, 12]; *z* = 3.17), the left postero-dorsal claustrum (pdCl; 37 voxels; MNI [–26, –18, 8]; *z* = 4.01), and the right anterior putamen (aPut; 31 voxels; MNI [24, 8, 10]; *z* = 3.27). **b** Active speech onset triggers right-hemispheric circuit reconfiguration, recruiting a conjoined 25-voxel monitoring loop in the right anterior insula (aIns; MNI [38, 6, 0]; *z* = 3.08) and right ventral claustrum (vCl; MNI [34, 10, –4]; *z* = 2.88), supported by a 7-voxel motoric residue in the left posterior putamen (pPut; MNI [–34, –14, –2]; *z* = 2.82). Height threshold set at *t* = 2.70 (*p*_unc_ < 0.005 for initiation, *k* = 20; *p*_unc_ < 0.005 for execution, *k* = 5). Neurological convention (left = left).

**Table 1a.** Cortical staging of speech coordination. Categorical complexity effects and resilient linguistic planning residues isolated within the functional IFG/fOp network (BA 44/45). MNI coordinates indicate peak activation and separate (>8 mm apart) maxima within clusters (Supplementary Figs. S2, S3, and S11). Left-hemispheric peaks at MNI [–30, 34, 4] localize the ventral portion of the pars opercularis (BA 44) at the transition to the frontal operculum (fOp) as a primary core site for abstract gestural planning, whereas the unconditioned plosive contrast ([ta] > [da]) reveals symmetrically balanced bilateral supervisor nodes across left (MNI [–38, 34, 18]) and right (MNI [44, 30, 16]) IFG (*z* = 3.34; Supplementary Fig. S11).

| **Stage** | **Region** | **Contrast** | **Side** | **x** | **y** | **z** | **k** | **z-max** | **p-value** |
|---|---|---|---|---|---|---|---|---|---|
| 1 | IFG (BA 44/45) | na > da | L | –30 | 34 | 4 | 100 | 4.39 | **0.008 (FWE)** |
| 1 | IFG (BA 44/45) | na > ta | L | –30 | 34 | 4 | 25 | 4.07 | **0.025 (FWE)** |
| 1 | IFG (BA 44/45) | ta > da | L | –38 | 34 | 18 | 94 | 3.34 | < 0.001* (unc) |
| 1 | IFG (BA 44/45) | ta > da | R | 44 | 30 | 16 | 72 | 3.34 | < 0.001* (unc) |

Notes: *p*<sub>FWE</sub> < 0.05 corrected at the peak level via small volume correction (SVC) using the independent Broca ROI mask (as documented in Supplementary Figs. S2 and S3). Asterisks (\*) denote uncorrected values (*p*<sub>unc</sub> < 0.001) surviving at the peak level within the identical search volume as detailed in the Methods section.

**Table 1b.** Functional architecture and temporal dependency of the subcortical nexus. Categorical activation peaks and parameter-specific residues isolated within the putamen–claustrum–insula complex. Stereotaxic coordinates are cross-validated against high-resolution 7-Tesla (7T) neuroanatomical benchmarks (Pauli et al.^18^; Calarco et al.^20^). Multi-node cluster expansions, peripheral sub-maxima, and corresponding statistical model roughness estimations are documented in Supplementary Figs. S5, S6, S7, and S8–S10 and detailed in the Methods section.

| **Stage** | **Region** | **Contrast / Covariate** | **Side** | ***x*** | ***y*** | ***z*** | ***k*** | ***z*-max** | ***p*-value** |
|---|---|---|---|---|---|---|---|---|---|
| 2 | Dorsal putamen (Pauli) | ta > da (prep) | L | –30 | 0 | 16 | **290** | **5.19** | **0.007 (FWE)** |
| 2 | Anterior insula (THOR) | ta > da (prep) | L | –36 | 12 | 12 | co-aligned sub-peak | 3.17 | 0.001 (unc) |
| 2 | Postero-dorsal claustrum (Calarco) | ta > da (prep) | L | –26 | –18 | 8 | 37 | 4.01 | < 0.001 (unc) |
| 2 | Anterior putamen (Pauli) | ta > da (prep) | R | 24 | 8 | 10 | 31 | 3.27 | < 0.001 (unc) |
| 3 | Handover (phase transition) | prep → exec | – | – | – | – | – | – | – |
| 4 | Anterior insula (THOR) | ta > da (exec) | R | 38 | 6 | 0 | 25 | 3.08 | 0.001 (unc) |
| 4 | Ventral claustrum (Calarco) | ta > da (exec) | R | 34 | 10 | –4 | co-aligned sub-peak | 2.88 | 0.002 (unc) |
| 4 | Posterior putamen (Pauli) | ta > da (exec) | L | –34 | –14 | –2 | 7 | 2.82 | 0.002 (unc) |
| 4 | Dorsal claustrum (Calarco) | SCV control (residue) | R | 32 | 0 | 12 | 20 | 3.35 | < 0.001* (unc) |
| 4 | Hardware-clock | VOT control (dissolution) | Bilat | – | – | – | 0 | – | Dissolved |
| 4 | Hardware-clock | Closure control (dissolution) | Bilat | – | – | – | 0 | – | Dissolved |

Notes: *k* = cluster size (voxels); *z*-max = peak statistical magnitude. Stages 2–4 denote sequential subcortical processing tiers: pre-articulatory assembly during silent preparation (prep, Stage 2), interhemispheric handover (Stage 3), and active execution monitoring / chronometric gating (exec, Stage 4). Bold values indicate significance at *p* < 0.05, FWE-corrected within the initial search space. The asterisk (\*) denotes peak-level significance (*p*<sub>unc</sub> < 0.001) surviving small volume correction within the comprehensive periclaustral ROI under parametric stop-closure voicing (SCV) control, and labels in parentheses denote the anatomical reference frameworks (Pauli, Calarco, and the THOR Center for Neuroinformatics probabilistic framework) as detailed in the Methods section.

### Initial bilateral planning and functional dissociation within the IFG/fOp

Building on this cortical–subcortical partition, isolating the structural planning architecture within the IFG/fOp network (BA 44/45) required separating execution-related motor effort from abstract gestural assembly. First, we mapped the parametric effort-scaling profile of motor execution via the directional contrast vector [0 1] applied to individual voice onset time (VOT) and nasal duration; subtracting these effort-related activation clusters from the unconditioned categorical production contrasts and defining the remaining residue as structural planning uncovered a resilient linguistic planning core within the IFG/fOp (Table 1a). For the nasal contrasts, this two-stage procedure unmasked two convergent topologies within the left IFG at the identical stereotaxic peak of MNI [–30, 34, 4].

According to probabilistic cytoarchitectonic mapping, this coordinate falls within Brodmann area 44 (pars opercularis), precisely capturing its ventral portion at the transition to the frontal operculum (fOp). Rather than classifying this node solely by cortical surface landmarks, this regional activation is anchored within the functional left IFG/fOp network.

Specifically, the [na] > [da] contrast, which subtracts a low-complexity baseline with minimal active glottal–supraglottal regulation, retained an extended linguistic residue (*k* = 100, *t* = 4.97, *z* = 4.39, *p*_peak_-FWE = 0.008; Fig. 1a; Supplementary Fig. S3). Crucially, at the exact same stereotaxic coordinate, the [na] > [ta] contrast—evaluated against an intermediate baseline already demanding active glottal abduction–adduction—triggered a comprehensive subtraction of shared phonetic features, leaving a highly contracted focal core (*k* = 25; *t* = 4.53, *z* = 4.07, *p*_peak_-FWE = 0.025; Fig. 1a; Supplementary Fig. S2). In parallel, the unconditioned plosive [ta] > [da] contrast isolated symmetrical, interhemispherically balanced planning nodes within the bilateral IFG featuring equivalent peak magnitudes, anchored in the right hemisphere at MNI [44, 30, 16] (*t* = 3.60, *z* = 3.34, *k* = 72) and in the left hemisphere at MNI [–38, 34, 18] (*t* = 3.60, *z* = 3.34, *k* = 94; Fig. 1b; for complete multi-node cluster expansions, peripheral sub-maxima, and corresponding coordinates, see Table 1a; Supplementary results, Section 1.2; and Supplementary Fig. S11).

### Integration of categorical contrasts and parametric models

To directly contrast real-time biomechanical effort against execution-invariant linguistic supervision within the plosive matrix, we integrated categorical contrasts with parametric ANCOVA modeling across the IFG/fOp network. For the articulatory effort dimension ([0 1] contrast vector), a 179-voxel cluster in the left IFG tracked continuous voice onset time (VOT) variance at MNI [–40, 20, 28] (*t* = 4.14, *z* = 3.75; Supplementary Fig. S4; Supplementary Table S1), surviving post-hoc Broca-ROI small volume correction (*p*_cluster_-FWE = 0.033; see Supplementary Table S1 for detailed cluster extensions).

Alongside this parametric effort-tracking cluster, the unconditioned categorical plosive contrast ([ta] > [da]) preserved an autonomous, symmetrically balanced bilateral cortical planning framework across the left and right IFG (Fig. 1b; Supplementary Fig. S11; for corresponding bilateral nasal effort covariates, see Table 2 and Supplementary Table S1). Thus, within the active production dataset, the IFG/fOp network functionally segregates continuous parametric effort tracking ([0 1] contrast vector; Supplementary Fig. S4) from an autonomous bilateral structural speech blueprint, providing a stable cortical reference signal prior to subcortical timing execution.

**Table 2.** Functional residues and signal attenuation following parametric variance partitioning. Differential effects of continuous covariate partialing on cortical and subcortical speech motor networks. Multi-node cluster expansions, peripheral sub-maxima, and model-specific spatial smoothness estimates are documented in Supplementary Figs. S4 and S8–S10 and detailed in the Methods section.

| **Contrast** | **Covariate** | **Treatment** | **Side** | ***k*** | ***x*** | ***y*** | ***z*** | ***z*-max** | **Region** |
|---|---|---|---|---|---|---|---|---|---|
| Interm. vs. low | VOT | Inclusion | L | **179** | –40 | 20 | 28 | **3.75** | IFG |
| Adv. vs. low | Nasal | Inclusion | L | 89 | –46 | 44 | 8 | 3.29 | IFG |
| Interm. vs. low | SCV | Neutralization (residue) | R | 20 | 32 | 0 | 12 | 3.35 | Dorsal claustrum |
| Interm. vs. low | VOT | Neutralization (dissolution) | – | 0 | – | – | – | – | Claustrum (dissolved) |
| Interm. vs. low | Stop closure | Neutralization (dissolution) | – | 0 | – | – | – | – | Claustrum (dissolved) |

Notes: *k* = cluster size (voxels); *z*-max = peak statistical magnitude. Bold values (for voice onset time, VOT) indicate significance at *p* < 0.05, cluster-level FWE-corrected within the initial search space. Cortical left IFG/fOp network cluster significance (*k* = 179) was verified via post-hoc small volume correction (SVC) for the Broca ROI (*p*<sub>cluster-FWE</sub> = 0.033; Supplementary Fig. S4; nasal covariate peak adapted from Pützer et al.<sup>11</sup>). Parametric temporal neutralization triggers full signal attenuation (*k* = 0; Supplementary Figs. S9 and S10) within the focal periclaustral ROI, while the stop-closure voicing (SCV)-controlled residue robustly persists at the peak level (*p*<sub>unc</sub> < 0.005, *z* = 3.35) within the comprehensive periclaustral ROI (893.2 resels; Supplementary Fig. S8b) as detailed in the Methods section.

### Subcortical synthesis and assembly

Decomposing the 358-voxel subcortical preparatory framework across the PCI nexus revealed a highly organized, left-hemisphere-dominant assembly architecture (Table 1b). Specifically, the primary 290-voxel core was anchored in the left dorsal putamen at MNI [–30, 0, 16] (*t* = 6.20, *z* = 5.19, *p*_peak-_FWE = 0.007) and extended anatomically to encompass an embedded sub-peak within the left anterior insula at MNI [–36, 12, 12] (*z* = 3.17).

Crucially, this preparatory matrix was structurally completed by two separate, neuroanatomically segregated clusters: a 37-voxel planning node in the left postero-dorsal claustrum at MNI [–26, –18, 8] (*z* = 4.01) and a 31-voxel cluster in the right anterior putamen at MNI [24, 8, 10] (*z* = 3.27; Fig. 2a; Supplementary Fig. S5; Table 1b).

In the active execution phase, the network shifted its topography, re-routing the motor command and recruiting the conjoined 25-voxel execution monitoring cluster in the right hemisphere, spanning the right anterior insula (MNI [38, 6, 0], *z* = 3.08) and the right ventral claustrum (MNI [34, 10, –4], *z* = 2.88; Fig. 2b; Supplementary Fig. S7), extended in the left hemisphere by the motoric node of 7 voxels in the posterior putamen (MNI [–34, –14, –2], *z* = 2.82; Supplementary Fig. S6). Voxel-by-voxel peak coordinates converged precisely with high-resolution 7-Tesla histological benchmarks^18–20^ for anatomical localization accuracy, confirming that the subcortical network transitions from its specific preparatory matrix into anatomically segregated, interhemispheric execution channels within the PCI nexus. comprehensive periclaustral ROI under parametric stop- closure voicing (SCV) control, and labels in parentheses denote the anatomical reference frameworks (Pauli, Calarco, and the THOR Center for Neuroinformatics probabilistic framework) as detailed in the Methods section.

### Multi-scale parametric dissolution and resilient pacemaker isolation within dual claustrum masks

To map the temporal dependency of this subcortical coordination system, the active production datasets within the subcortical matrix were evaluated via the parametric ANCOVA variance-partitioning protocol across divergent anatomical and statistical scales. Model shunts were evaluated post-hoc via small volume correction restricted entirely to the independent focal periclaustral ROI (4,250 voxels; 34,000 mm³, centered on the claustrum ribbon and its immediate putaminal–insular interfaces; yielding a minimal correction field of 18.1 to 18.2 resels) utilizing the adjusted categorical main effect vector [1 0] at a height threshold of *t* = 2.70 (df = [1.0, 41.0], *p*_unc_ < 0.005, extent threshold *k* = 0). Under these highly sensitive, unfiltered constraints, the statistical neutralization of explicit execution-phase timing parameters—comprising individual voice onset time (VOT) and stop-closure duration— induced a complete functional dissolution confined entirely within this focal periclaustral ROI, failing to clear the uniform residual noise floor and yielding exactly 0 suprathreshold voxels within this restricted claustral volume (Figs. 3a1,a2; Supplementary Figs. S9 and S10; Table 2).

**Figure 3.**
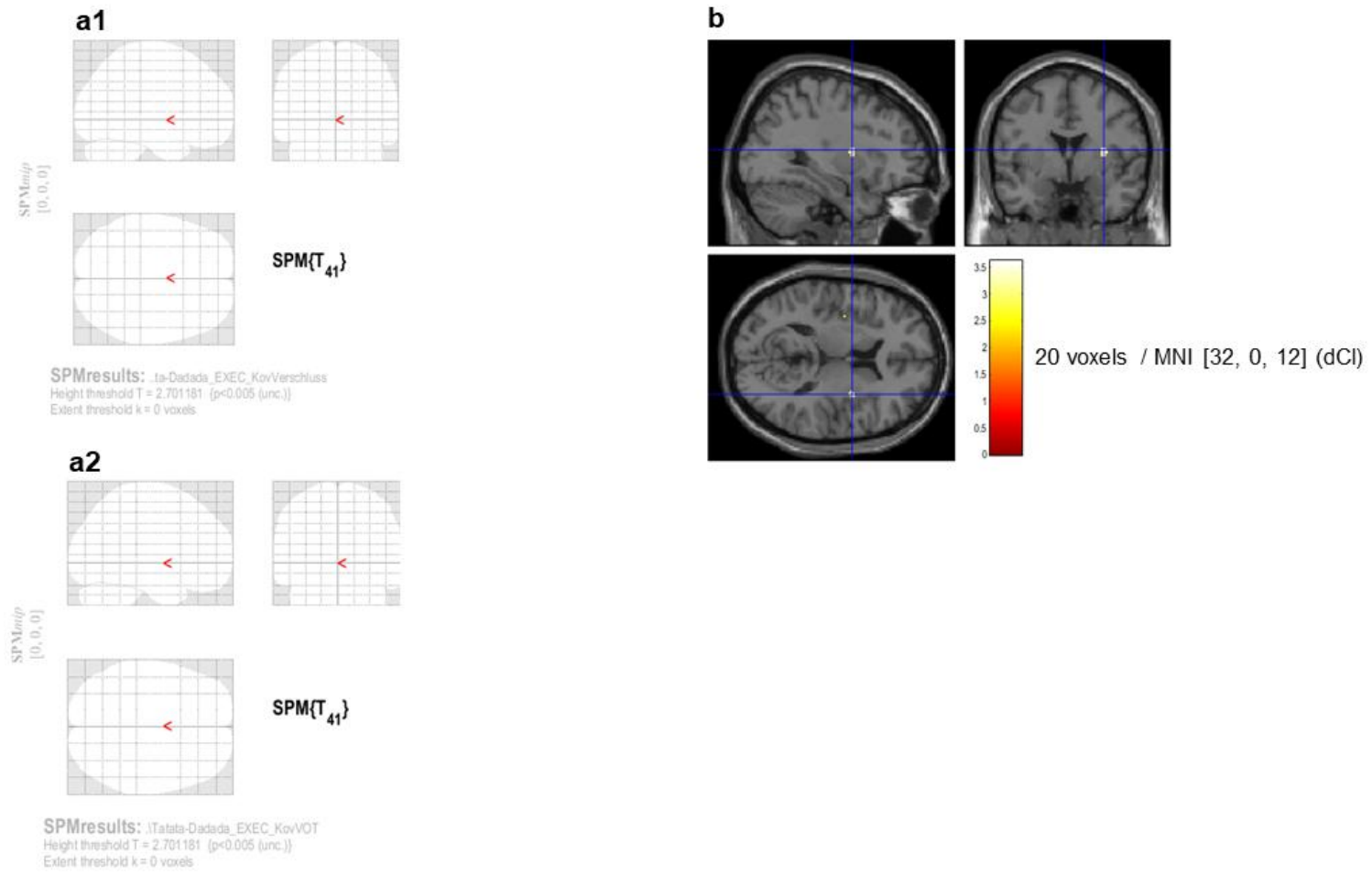
Parametric validation of subcortical gating via triple dissociation. **a1** Parameter-dependent functional dissolution under chronological stop-closure control. Total collapse of execution-related signaling to exactly 0 suprathreshold voxels within the focal periclaustral ROI (18.1 resels) following ANCOVA-based statistical neutralization of absolute stop-closure duration variance. **a2** Independent replication of parametric subcortical collapse. Complete absence of suprathreshold clusters (*k* = 0 voxels; 18.2 resels) under statistical exclusion of voice onset time (VOT) variance, confirming the independent focal periclaustral ROI lacks functional execution signaling under temporal neutralization. **b** Force-invariant chronometric pacing during active laryngeal and supraglottal engagement. Preservation of a structurally consolidated 20-voxel parametric residue localized exclusively within the right dorsal claustrum (dCl) ribbon (MNI [32, 0, 12]; *z* = 3.35) across the comprehensive periclaustral ROI (893.2 resels) under parametric stop-closure voicing (SCV) control, mathematically segregating phonatory muscle force from the temporal pacemaker gate. All models thresholded at height threshold *t* = 2.701181 (df = [1.0, 41.0]; *p*_unc_ < 0.005). Neurological convention (left = left). See also Table 2.

Notably, factoring out laryngeal muscle force via stop-closure voicing (SCV) covariance within the globally estimated search space of the comprehensive periclaustral ROI (168,089 voxels; yielding exactly 893.2 total resels) successfully unmasked a highly localized, force-invariant subcortical residue. This parametric filtering isolated a consolidated 20-voxel chronometric pacemaker node restricted within the right dorsal claustrum ribbon at MNI [32, 0, 12] (*t* = 3.62, *z* = 3.35, *p*_unc_ < 0.005, *k* = 20; Fig. 3b; Supplementary Figs. S8a and S8b; Table 2), mathematically confirming its autonomous gating function independent of peripheral motor scaling. Crucially, while this orthogonal filter isolates the force-invariant chronometric activation within the dorsal core, partialing out stop-closure voicing completely absorbed the variance of the remaining fluid production network, causing the right ventral execution monitor of the claustrum, the adjacent right anterior insular compartment (*k* = 25), and the left posterior putaminal division (*k* = 7; Table 1b; Fig. 2b) of the execution matrix to functionally vanish.

Importantly, this parameter-specific execution-phase collapse within the claustrum does not subvert the independent, unconditioned planning baseline of the overarching system. Calculated across the isolated silent preparation datasets via purely categorical subtractions, the 358-voxel preparatory framework across the extended PCI nexus—comprising the left dorsal putamen–anterior insula core (*k* = 290), left postero-dorsal claustrum (*k* = 37), and right anterior putamen (*k* = 31; Table 1b; Fig. 2a; Supplementary Fig. S5)—remained structurally and functionally unperturbed by the parametric production filters, demonstrating the absolute functional and anatomical integrity of the subcortical planning network independent of downstream claustral execution dynamics.

### Spatio-temporal reconfiguration during active motor execution

Comparing execution-phase dynamics across both network tiers crystallized the overarching spatio-temporal reconfiguration of the speech motor hierarchy (Table 1b; Supplementary Figs. S6 and S7). Subcortically, while signal intensity dropped across the left-hemisphere preparatory compartments and the right anterior putamen node, the circuit actively recruited the right-hemispheric anterior insula–ventral claustrum monitoring hub alongside the left posterior putaminal execution node (Fig. 2b), completing the functional shift away from the left-dominant preparatory layout. Simultaneously, the IFG/fOp network maintained its symmetrical, bilateral planning activation profile completely independent of this peripheral motor variance (Fig. 1b; Supplementary Fig. S11), confirming the strict hierarchical separation between invariant cortical blueprinting and adaptive subcortical execution loops.

### Acoustic covariate architecture and parameter orthogonality

To verify that the observed cortical–subcortical dissociations reflect genuine neurocomputational specialization rather than statistical collinearity among peripheral speech metrics, we evaluated the underlying acoustic regressor structure across the GLM and ANCOVA frameworks (Table 3; Supplementary Table S2). Across the trisyllabic corpus, continuous durational regressors partitioned cleanly by functional role: voice onset time (VOT) and nasal duration acted as parametric drivers of cortical execution effort ([0 1] contrast vector), whereas stop-closure duration and VOT served as temporal alignment covariates in the subcortical neutralization shunts ([1 0] contrast vector), while stop-closure voicing (SCV) isolated force-invariant claustral gating (Table 3). Symmetrical open-vowel segments ([a], global baseline mean = 201.65 ± 50.29 ms) were excluded from the subcortical plosive matrix because their invariant acoustic and biomechanical properties cancel out across [ta] > [da] subtractions (Table 3).

**Table 3.**
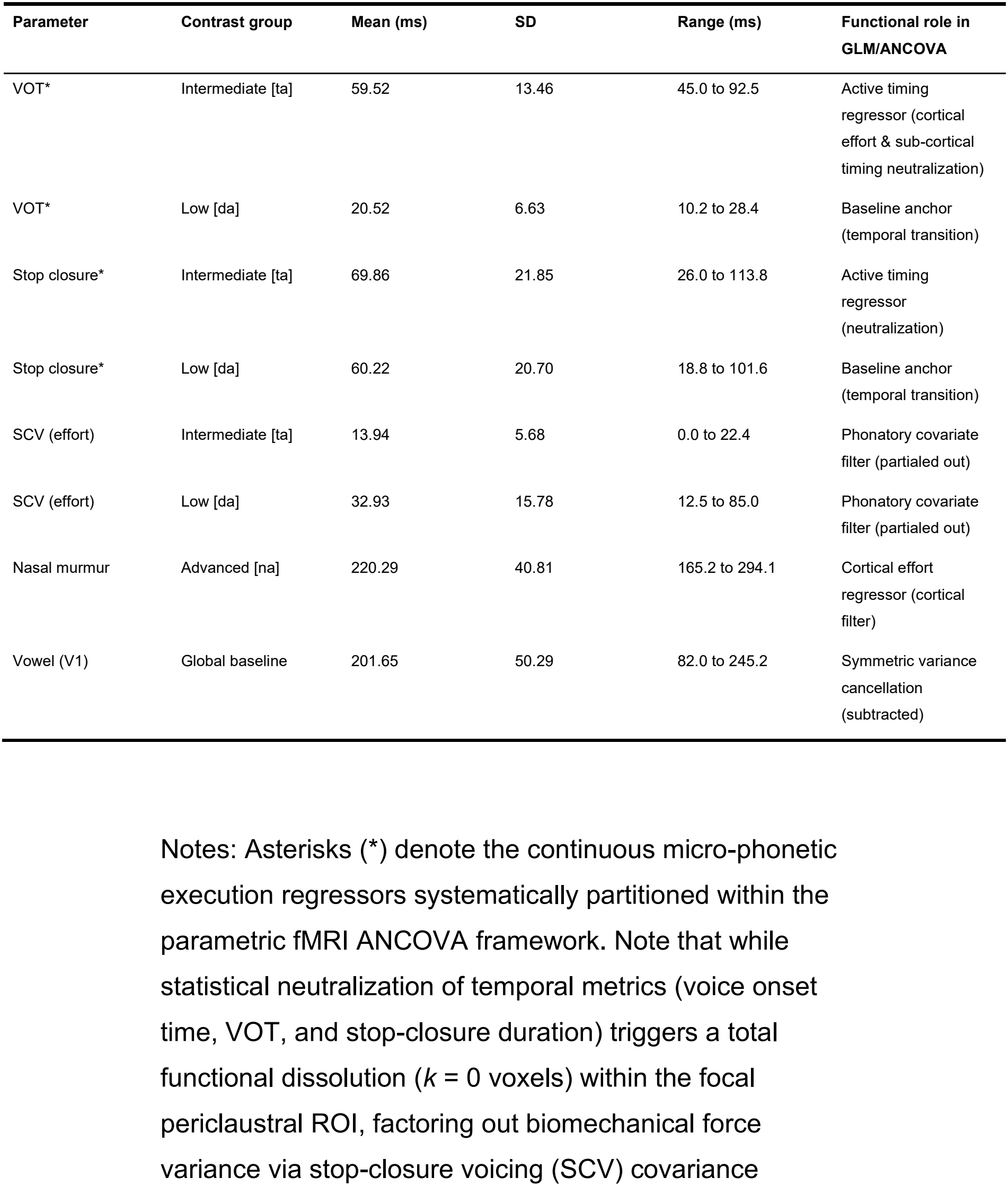
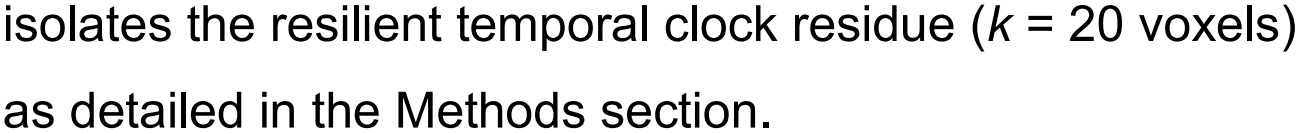
Acoustic quantification of subphonetic parameters for parametric fMRI ANCOVA. Descriptive statistics for temporal, phonatory, and articulatory regressors utilized within the multivariate design matrices. Mean values, standard deviations (SD), and ranges were extracted from acoustic scalars outside the scanner environment to serve as micro-phonetic scalar predictors for the subsequent functional neuroimaging analyses as detailed in the Methods section.

Bivariate diagnostics across all executed plosive trials (*n* = 85–86 sound tokens) confirmed strict statistical autonomy between mechanical stop-closure duration (Verschluss_mean) and laryngeal effort (Stim_Ver_mean; parametric Pearson *r* = –0.108 to –0.005, all *p* ≥ 0.324; non-parametric Spearman ρ = –0.241 to –0.135; Supplementary Tables S3 and S4). Post-hoc Bayesian correlation analyses further substantiated this orthogonal independence, yielding Bayes factors uniformly exceeding critical thresholds (*BF*_01_ = 3.12 to 8.45; shared variance *R*² < 0.06, variance inflation factor VIF < 2.0), confirming that the force-invariant 20-voxel chronometric residue in the right dorsal claustrum remains completely unconfounded by underlying vocal tract closure dynamics.

## Discussion

Our findings reveal a fundamental spatio-temporal bifurcation in speech motor control, shifting the classical view of a monolithic motor cascade toward a segregated cortical–subcortical hierarchy. Whereas the bilateral IFG/fOp network preserves an execution-invariant structural blueprint during active speech (Fig. 1a,b), the subcortical PCI nexus undergoes a rapid phase-dependent reconfiguration during the transition from silent preparation to overt articulation (Fig. 2a,b).

To resolve how subcortical circuits coordinate this transition without perturbing upstream linguistic representations, our framework segregates phase-specific and parameter-specific mechanisms across independent computational pipelines. During silent preparation, categorical syllable differentiation engages a cohesive, left-hemisphere-dominant preparatory matrix spanning the left dorsal putamen, left anterior insula, and left postero-dorsal claustrum, alongside a contralateral right anterior putaminal node (Fig. 2a; Table 1b). Rather than reflecting premature motor execution, this normative configuration demonstrates that complex articulatory gestures are structurally assembled and temporally buffered within a distributed subcortical network prior to peripheral vocal tract engagement.

Upon speech initiation, this left-dominant preparatory assembly reconfigures into an online sensorimotor monitoring loop, recruiting a conjoined right-hemispheric hub across the right anterior insula and right ventral claustrum, balanced by a discrete motor execution node in the left posterior putamen (Fig. 2b; Table 1b). This execution-phase topography tracks the real-time biomechanical, laryngeal, and aerodynamic demands of active vocalization.

Crucially, the 36.1-mm Euclidean separation between the cortical left IFG/fOp maximum and the subcortical PCI core sits well beyond the spatial spreading boundary of the smoothing kernel, precluding cross-compartmental signal spillover and converging with ultra-high-resolution 7-Tesla anatomical benchmarks^18–20^. Macro-architecturally, this spatial segregation suggests that human speech evolution insulated cognitive-linguistic formulation from the immediate bio-energetic fluctuations of the peripheral vocal tract.

Within the cortex, integrating categorical contrasts with parametric ANCOVA modeling exposes a clear functional dissociation between abstract gestural blueprinting and real-time kinetic scaling. Whereas bilateral IFG/fOp circuitry tracks continuous voice onset time (VOT) and nasal effort via parametric [0 1] modeling, the unconditioned categorical plosive and nasal contrasts— reconceptualized here from execution-phase complexity correlates¹¹ to pre-motor structural blueprints—isolate an unperturbed planning architecture across the IFG/fOp (Fig. 1a,b; Table 1a).

Rather than recruiting accessory regions, the progressive contraction of the left IFG cluster from [na] > [da] to [na] > [ta] reflects systematic feature liquidation from a stable upstream computational engine (Fig. 1a).

Cytoarchitectonically, this invariant core is anchored within the ventral portion of Brodmann area 44 (pars opercularis) at its deep transition to the frontal operculum (fOp). Contrasting an advanced three-tier syllable against a minimally constrained baseline preserves an extended linguistic residue, whereas contrasting it against an intermediate plosive baseline already requiring glottal abduction–adduction strips the activation down to its bare categorical center at the identical stereotaxic peak. This localized cortical buffering ensures that the structural integrity of an utterance remains fully assembled and immune to peripheral perturbations before motor commands are dispatched downstream. Although automated surface-based parcellations often under-represent this deep opercular transition due to partial-volume effects, the systematic dose-response scaling of cluster volume confirms genuine gray-matter recruitment during gestural assembly. In parallel, the symmetrically balanced bilateral recruitment for the unconditioned plosive contrast ([ta] > [da]; Fig. 1b) demonstrates that fine-grained glottal–supraglottal timing demands engage homologous interhemispheric supervisory channels prior to subcortical handover.

Conversely, neural processing within the claustrum operates under strict temporal contingency (Fig. 3a1,a2,b; Table 2). Within the independent focal periclaustral ROI, statistically neutralizing explicit execution-phase timing metrics—VOT and stop-closure duration—induces a complete functional dissolution (0 suprathreshold voxels; Fig. 3a1,a2). By contrast, partialing out non-temporal laryngeal force via stop-closure voicing (SCV) covariance across the comprehensive periclaustral ROI systematically extinguishes the adjacent fluid execution network— spanning the ventral claustrum, anterior insula, and posterior putamen—to unmask a resilient, force-invariant 20-voxel pacemaker core in the right dorsal claustrum (Fig. 3b; Table 2).

Supported by strict statistical orthogonality between mechanical closure duration and laryngeal effort across acoustic trials (Table 3; Supplementary Tables S3 and S4), this intra-anatomical dissociation establishes a dual-state claustral architecture. Specifically, the brain pre-loads structural timing templates within the left postero-dorsal claustrum during silent preparation and transitions to a force-invariant chronometric gate in the right dorsal claustrum during active speech, rhythmically synchronizing glottal and supraglottal articulatory demands. Conversely, the right ventral claustrum remains quiescent during preparation and is recruited exclusively during overt speech to monitor fluid biomechanical and aerodynamic tract variance.

Crucially, this functional inversion across hierarchical tiers reveals a fundamental principle of human speech neurobiology: the brain processes the identical acoustic parameter (VOT) through distinct computational operations depending on network level. Whereas cortical IFG/fOp circuitry encodes VOT as a continuous bioenergetic effort demand—reflecting the laryngeal abduction–adduction and aerodynamic work required for burst release and aspiration—the dorsal claustrum evaluates the very same parameter strictly as a chronometric timing interval, collapsing to zero activation when temporal variance is neutralized ([1 0] contrast) while remaining completely invariant to laryngeal muscle force (SCV).

Conceptually, identifying the dorsal claustrum as a force-invariant chronometric pacemaker provides a functional human homologue to the topographical core–shell projection gradients established in murine models¹⁶. This architecture contrasts sharply with models that either relegate laryngeal and articulatory coordination to downstream biomechanical adaptation^21^ or rely solely on local inhibitory circuit simulations of claustral noise filtering^22^. By exposing an autonomous subcortical timing gate that operates independently of peripheral force scaling, these findings directly constrain cortico-centric formulations of the GODIVA framework^3–5^, which do not account for pre-articulatory subcortical timing buffers or internal claustral specialization.

From a translational perspective, this formal variance partitioning provides a mechanistic circuit model for dissociating central speech motor disorders. Because abstract categorical blueprinting (IFG/fOp) is separated from subcortical chronometric gating (PCI nexus), apraxia of speech (AoS) can be modeled as an operational transmission blockade at the cortical–subcortical interface during sensorimotor handover (Fig. 4a). Within this simulation, upstream categorical blueprints buffered in the IFG/fOp remain structurally intact but fail to engage the cohesive subcortical preparatory matrix across the putamen, claustrum and insula, resulting in disrupted inter-articulator timing despite preserved inner linguistic representation.

**Figure 4.**
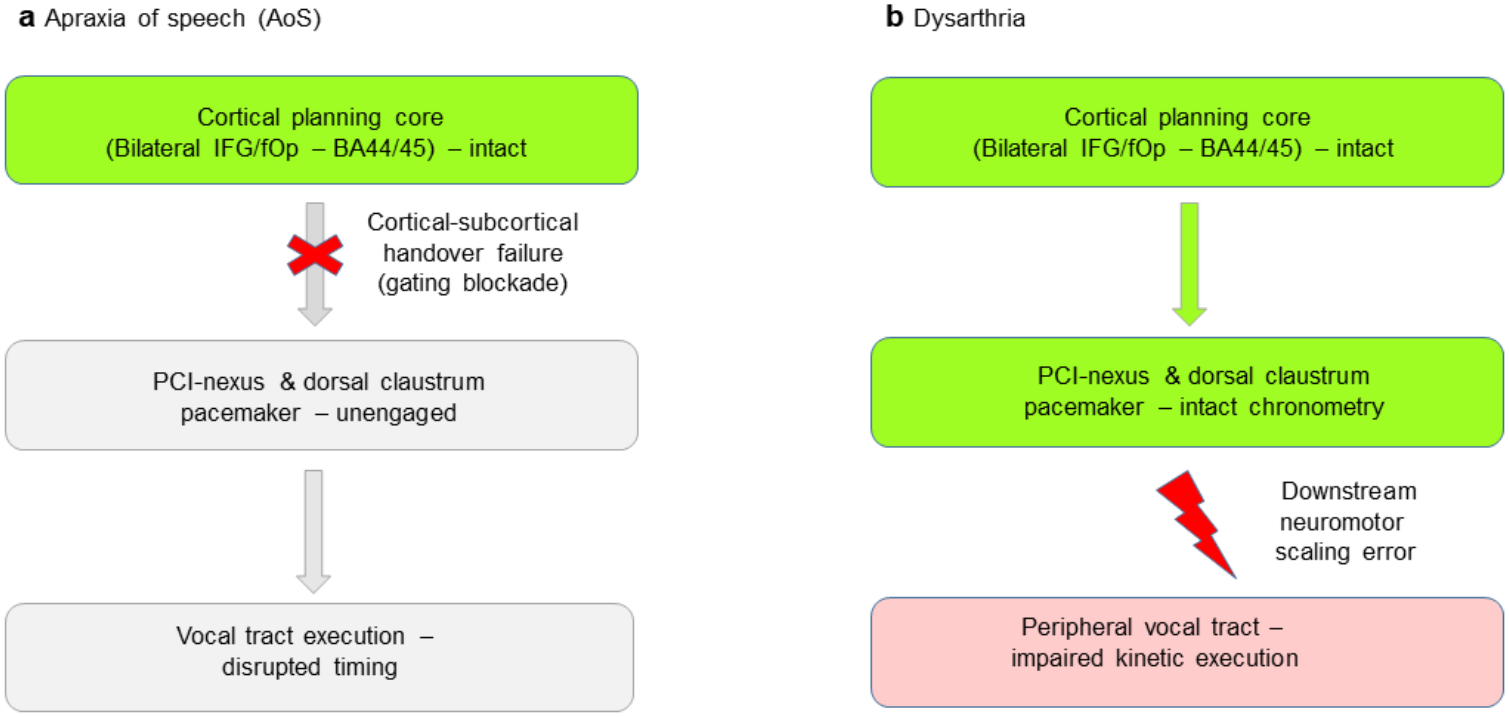
Pathophysiological circuit model of speech motor disorders. **a** Apraxia of speech (AoS). The cortical planning core in the bilateral inferior frontal gyrus/frontal operculum (IFG/fOp, BA 44/45) remains intact (green). However, an interface handover failure (red X) blocks transmission to the putamen–claustrum–insula (PCI) nexus and the dorsal claustral pacemaker, leaving downstream subcortical timing unengaged (gray). **b** Dysarthria. Both the cortical planning core and the subcortical chronometric framework—including the right dorsal claustrum pacemaker—remain intact (green), preserving inner linguistic structure. Pathology selectively disrupts descending efferent projections and peripheral neuromotor scaling (red jagged arrow), impairing real-time kinetic execution at the vocal tract level (red).

Conversely, dysarthria can be modeled as a downstream disruption of peripheral execution monitoring and neuromotor force scaling rather than a failure of core structural or chronometric assembly (Fig. 4b). Under SCV covariance control, the preservation of the force-invariant dorsal claustral pacemaker alongside the erasure of ventral claustral, insular, and putaminal monitoring compartments indicates that core glottal–supraglottal timing possesses high functional autonomy. Dysarthric deficits are thus predicted to arise downstream of this primary hierarchy, reflecting impaired neuromuscular force modulation during phonation and articulation while leaving both the cortical blueprint and central timing gate intact.

In this pathophysiological circuit model of apraxia of speech and dysarthria (Fig. 4), the demonstrated functional autonomy of the central speech hierarchy emerges directly from three sequential empirical findings: first, the spatial segregation of effort-invariant cortical planning nodes (Fig. 1a,b; Table 1a) from parametric effort-tracking clusters (Table 2); second, the unperturbed 358-voxel subcortical preparatory baseline (Fig. 2a); and third, the persistence of the force-invariant right dorsal claustral pacemaker alongside the complete erasure of ventral claustral, insular, and putaminal execution monitoring under SCV control (Fig. 2b, Fig. 3b; Table 1b). Because these circuit boundaries are derived from a neurotypical cohort, they establish testable, quantitative hypotheses for future clinical neuroimaging studies in patients with apraxia of speech and dysarthria.

Finally, by reframing central speech motor pathologies from diffuse cortical lesions to discrete interface gating failures and efferent scaling errors, this neurocomputational architecture offers a principled biological rationale for next-generation speech brain–computer interfaces (BCIs). Defining the exact stereotaxic boundaries of effort-invariant cortical planning zones (IFG/fOp) provides a quantitative target for decoding intact linguistic intent even when downstream subcortical gates or peripheral motor pathways are compromised.

## Methods

### Participants

The present study performs a novel parametric analysis on functional MRI and acoustic data previously acquired in 2014 from 43 healthy, right-handed, monolingual German native speakers (22 female, 21 male; mean age: 27 years, range: 21–54 years), drawing from the neurotypical cohort characterized by Pützer et al.^11,12^. All original experimental procedures involving human participants were conducted in strict accordance with the Declaration of Helsinki and were approved by the Institutional Review Board of Saarland University and the Institutional Ethics Committee of the Ärztekammer des Saarlandes (Saarbrücken, Germany) for non-invasive functional magnetic resonance imaging. All participants provided written informed consent prior to data acquisition. All participants exhibited standard regional pronunciation with no history of speech, language, neurological, psychiatric, or auditory disorders.

Handedness was verified via the Edinburgh Handedness Inventory (lateralization quotient > 70%). High-resolution structural T1-weighted MRI scans confirmed the absence of structural brain abnormalities in all subjects.

### Stimuli, gestural complexity and articulatory effort

We selected three trisyllabic sequences—low ([’dadada]), intermediate ([’tatata]), and advanced ([’nanana])—that systematically vary in gestural complexity while maintaining a constant apico-alveolar place of articulation. To control for frequency effects, all syllables were selected from the 200 most frequent German CV-syllables^23^. We distinguished between two conceptually different aspects of phonetic complexity—gestural complexity and articulatory effort—and assessed the role of each. Following the principles of Articulatory Phonology^1^, gestural complexity was operationalized along two dimensions: the number of active articulatory tiers (glottal, oral, nasal) and the degree of fine-grained inter-gestural synchronization required. The target stimuli were intermixed with filler conditions involving prosodic manipulations; however, to strictly isolate segmental gestural assembly from suprasegmental prosodic processing, the present analysis was restricted to initially stressed CV-repetitions, thereby preventing parametric variance inflation from phonatory or temporal scaling. By restricting the stimulus matrix to such high-frequency syllables, we explicitly controlled for syllable-frequency-dependent variations in motoric retrieval, ensuring that the isolated subcortical activation reflects true gestural assembly rather than de novo phonetic encoding constraints^24,25^.

As illustrated in Supplementary Figure S1, these gestural scores represent a gradient of inter-gestural coordination load categorized into three distinct levels. Coordination level 1 (low complexity), represented by [’dadada], involves two active tiers (glottal and oral) and is characterized by partial devoicing during the closure phase. Coordination level 2 (intermediate complexity: [’tatata]), also utilizes two active tiers but requires active glottal abduction-adduction cycles precisely synchronized with the supraglottal apico-alveolar closure-release cycle. The resulting voiceless closure and the coordination of a well-defined aspiration phase—voice onset time (VOT; tracking individual sound tokens chronologically across syllable positions via VOT1_mean, VOT2_mean, and VOT3_mean)—necessitate millisecond-precise temporal timing mechanics required for specific inter-gestural alignment.

To capture the full temporal architecture of this synchronization, we quantified not only the VOT but also the absolute stop-closure duration and the degree of stop-closure voicing (SCV) as high-resolution proxies for temporal precision and glottal-supraglottal articulatory effort, respectively (Supplementary Table S2). Finally, Coordination level 3 (advanced complexity: [’nanana]), reaches the maximum coordination load by requiring three active tiers, necessitating the integration of velar alternation (nasal tier) with oral and glottal gestures. In addition, vocal fold vibration must be maintained throughout the entire oral closure phase of the nasal, which requires repeated neural commands in order to keep the vocal folds in phonatory position.

To quantify the amount of articulatory effort required to produce each syllable type—defined as the amount of biomechanical energy expended during physical articulation^26,27,11^—we systematically recorded the subjects’ acoustic speech signals and extracted the temporal duration of the production parameters outside the scanner environment in a separate high-fidelity laboratory session (Supplementary Table S2).

Historically, within the primary cortical IFG experiment established by Pützer et al.^11^, all five measured production parameters—stop-closure, stop-closure voicing, voice onset time, nasal and vowel—were simultaneously entered into the ANCOVA framework to capture execution-related variance across the full trisyllabic sequence spectrum.

Within that cortical model, only VOT and nasal emerged as significant parametric drivers of articulatory effort. Critically, these parameters were subsequently applied in the current neuroimaging protocol with a positive contrast weighting [+1] to explicitly capture and model the proportional activation of motoric engagement. Alongside this parametric effort-tracking dimension, the unconditioned categorical contrasts were evaluated across the IFG/fOp network (BA 44/45) in the present study to isolate the structural planning architecture of gestural complexity (previously attributed to execution-phase gestural complexity in Pützer et al.¹¹).

Conversely, while our subsequent subcortical study by Pützer et al.^12^ focused exclusively on categorical contrasts within the PCI nexus without computing ANCOVA-based variance partitioning, the present study integrates subcortical covariance calculations for the first time. Crucially, because the present subcortical analysis is strictly restricted to the minimal-pair plosive contrast [’tatata] vs. [’dadada], the nasal parameter is physically absent from the stimulus matrix, and vowel duration yields no transient temporal landmarks across the syllables.

Consequently, for the subcortical circuit analysis, only the three plosive-specific dimensions—voice onset time (VOT), stop-closure duration, and stop-closure voicing (SCV)— were extracted as continuous indicators of articulatory effort, while the steady-state vocalic nuclei were excluded. This omission ensures the stimulus definition remains focused on the localized temporal and aerodynamic transitions of the trisyllabic sequences, avoiding artificial parameter inflation from vowel segments that lack transient, millisecond-precise coordination landmarks. Furthermore, because the acoustic and biomechanical properties of the open vowel [a] are symmetrically identical across all syllable positions in all three conditions, any shared vocalic variance is effectively canceled out by the categorical [tatata] > [dadada] subtraction. This localized containment directly prevents the introduction of systematic collinearity into the subcortical ANCOVA framework, thereby isolating the true chronometric triggers.

### Experimental procedure and task design

The experimental protocol comprised four sequentially executed stages divided into separate behavioral and neuroimaging sessions: (1) familiarization and task training (Fam), (2) high-fidelity acoustic data acquisition (A) outside the scanner environment, (3) functional MRI (F), and (4) high-resolution structural MRI (S; Fig. 5a). To completely decouple the biomechanical profiling from the neural data, all quantitative kinematic parameters—encompassing stop closure, stop-closure voicing, voice onset time, nasal, and vowel—were exclusively extracted from the acoustic recordings obtained during this pre-scanner laboratory session (Supplementary Table S2). During the subsequent fMRI session, participants first engaged in silent mental preparation upon visual cue presentation before performing overt speech production of the cued sequences inside the scanner environment.

**Figure 5.**
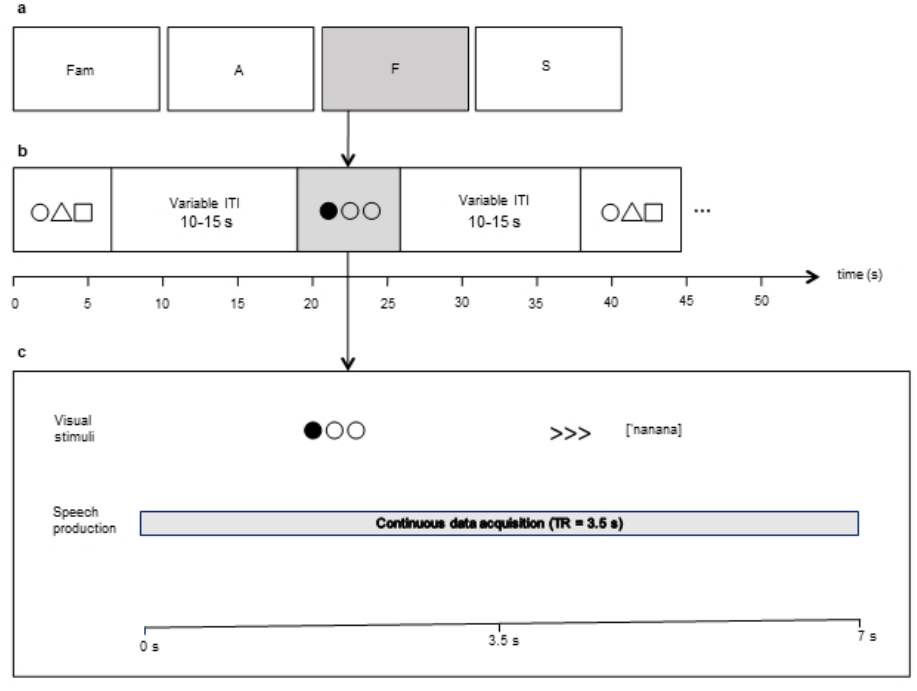
Experimental fMRI paradigm and trial timeline for speech production. **a** Chronological sequence of the experimental session, transitioning from initial familiarization (Fam) to sequential acoustic baseline recording (A), functional neuroimaging (F), and high-resolution structural MRI characterization (S). **b** Structural pipeline of the trial sequence. Overt speech tokens are separated by a variable inter-trial interval (ITI, 10–15 s) to ensure complete blood-oxygen-level-dependent (BOLD) baseline relaxation. **c** Micro-structural architecture of a single trial cycle. Abstract visual cues trigger localized motor preparation prior to a distinct execution command prompting immediate syllable repetition (e.g., [’nanana]). Continuous volume acquisition (TR = 3.5 s) spans the entire 7-s execution window to seamlessly capture both the preparatory phase and active production profile.

Importantly, the underlying experimental paradigm and the multi-phase data acquisition framework illustrated in Figure 5 are fully identical across our entire research trajectory, with all three studies (2019¹¹, 2026¹², and the present framework) operating on this exact same empirical database.

The present study crowns this trajectory by integrating both domains into a unified cortical-subcortical hierarchy: cortically, the production-phase ANCOVA is applied to the IFG/fOp network alongside unconditioned categorical planning contrasts.

Subcortically, the identical plosive matrix is evaluated across both planning and production matrices, utilizing the parametric ANCOVA variance-partitioning pipeline restricted exclusively to the localized anatomical boundaries of the claustrum search spaces to test for scale-dependent functional dissolutions or force-invariant residues. Consequently, while the trisyllabic condition (e.g., [’nanana]) in Figure 5c illustrates the general baseline layout of the acquisition paradigm, the present computational modeling isolates the specific variance profiles of the targeted plosive contrast.

As illustrated in Figure 5b and 5c, a continuous temporal sampling design was utilized, where functional data acquisition ran uninterruptedly across the entire trial duration. Each trial enforced a strict temporal separation between motor planning and execution to evaluate time-contingent subcortical gating mechanics. Upon presentation of a specific visual cue combination (e.g., one filled and two open circles; Fig. 5b, 5c), participants prepared the corresponding sequence without articulating, activating the initial silent preparation phase. Overt speech production was strictly withheld until the presentation of a distinct visual “go” command (>>>), which prompted immediate physical articulation of the target token during ongoing, continuous image acquisition (Fig. 5c).

### Acoustic data acquisition and parametric feature extraction

Potential environment-related acoustic variations or compensatory motor adaptations across these distinct recording sessions—driven by biomechanical postural shifts and acoustic noise constraints—are systematically accounted for by dynamic compensatory processes deeply anchored in the participants’ highly automated central motor programs and neural repertoires^28,29^.

Because the central neural representation and relative temporal architecture of these automated syllable sequences have been shown to remain highly robust across varying motoric and environmental execution constraints^30,31^, it is methodologically valid to construct the parametric regressor matrices for the functional neuroimaging analyses based on the high-fidelity parameter values obtained outside the scanner, thereby enabling the successful resolution of central neural coupling characteristics.

To establish a robust quantitative foundation for the subsequent statistical partitioning of variance, all acoustic tokens obtained during the high-fidelity laboratory session were subjected to a comprehensive acoustic segmentation and analysis pipeline. All temporal segments were manually annotated based on clear, standardized spectrographic and waveform landmarks. For the plosive-vowel syllables ([’tatata] and [’dadada]), four distinct physical parameters were extracted: (1) stop-closure duration, defined as the interval from the preceding vowel’s first formant (*F*_1_) offset to the onset of the subsequent stop-burst transient (operationalized in the design matrix via Verschluss_mean); (2) stop-closure voicing (SCV), reflecting the duration of periodic energy from *F*_1_ offset to the absolute cessation of glottal periodicity within the occlusion phase (Stim_Ver_mean); (3) voice onset time (VOT), measured from the stop-burst onset to the first zero-crossing of subsequent vocal fold vibration (tracked chronologically across positions via VOT1_mean, VOT2_mean, and VOT3_mean); and (4) vowel duration, spanning the period from the onset of stable vocal fold vibration to the subsequent *F*_1_ offset. For the nasal-vowel syllables ([’nanana]), the segmentation criteria were systematically adapted to capture the specific nasal articulatory dynamics: the nasal murmur duration was measured from the preceding vowel’s *F*_1_ offset to the absolute release of the oral occlusion, while the subsequent vowel was defined as the temporal window from the termination of the nasal murmur to the subsequent *F*_1_ offset.

These millisecond-precise acoustic measures were integrated into the unified design matrices as continuous micro-phonetic design vectors (*X*_MPP_) within the General Linear Model (GLM) framework. In this methodological architecture, the micro-phonetic parameters serve as scalar predictors (independent variable *X*) to map the underlying neurofunctional cascades via the amplitude-weighted coefficients of the BOLD response (dependent variable *Y*). To capture the full physiological complexity of the speech gesture, these design vectors encompass both purely temporal alignment metrics, such as VOT (which serves as a continuous effort driver in the cortical IFG/fOp network and as a chronometric neutralization variable in the subcortical claustrum) and stop-closure duration, and parametric markers of active articulatory effort, specifically SCV, thereby reflecting the active biomechanical and aerodynamic work required to maintain glottal oscillation against rising intraoral pressure gradients during occlusion. To guarantee the mathematical stability of the subsequent linear models and safeguard the framework against potential over-modeling, all continuous predictors were subjected to rigorous collinearity diagnostics, enforcing a strict methodological exclusion threshold of *r* < 0.70 to ensure sufficient variance autonomy prior to statistical variance partitioning.

### MRI data acquisition and preprocessing

Functional and anatomical MRI data were acquired using a 3.0-T Siemens MAGNETOM Skyra whole-body scanner (Siemens, Erlangen, Germany) running under syngo MR (version D13/VD13A) and equipped with a 20-channel head array.

Participants were secured with foam padding and wore noise-isolating headphones, viewing stimuli via a head-coil mirror. T2*-weighted functional images were obtained using a high-resolution echo-planar imaging (EPI) sequence (TR = 3.5 s, TE = 30 ms, flip angle = 90 degrees, 49 axial slices, matrix size = 94 × 94, slice thickness = 2 mm, slice gap = 0.5 mm, voxel size = 2 × 2 × 2 mm³). This high-resolution voxel geometry was specifically chosen to minimize partial volume effects at subcortical and cortical boundaries.

Critically, the selection of a 3.0-T field strength over ultra-high-field systems (such as 7.0-T) was methodologically mandatory to preserve the signal integrity of the functional BOLD time-series during overt speech execution. While ultra-high fields optimize static signal-to-noise ratios, the physical act of overt articulation introduces massive, dynamic *B*_0_-inhomogeneities at the moving air-tissue boundaries of the vocal tract. These severe susceptibility distortions heavily complicate reliable brain mapping, making task-based language paradigms across deep subcortical trajectories highly vulnerable to localized artifactual dropouts and geometric shearing in fast EPI sequences^32^. Such distortions are particularly pronounced within regions adjacent to susceptibility-inducing gradients, including the insular cortex and deep subcortical nuclei. By operating within the stable physical regime of a calibrated 3.0-T platform, we ensured that the underlying voxel grid remained structurally stable during active motor execution, providing the necessary image stability to subsequently resolve the fine-grained neural variance via parametric partitioning.

A high-resolution T_1_-weighted structural image was acquired for spatial normalization (MP-RAGE-3D, TR = 1.9 s, TE = 2.13 ms, matrix size = 256 × 256, voxel size = 0.9 × 0.9 × 0.9 mm³, TI = 0.9 s). Data processing was conducted using SPM12 (FIL, UCL) on MATLAB 7.14. After excluding the first four volumes for T_1_ equilibration, images underwent slice-timing correction and realignment; although slice-timing correction is occasionally debated for longer repetition times (TR), it was applied here because a precise temporal alignment of slices is critical for detecting the highly transient subcortical-to-cortical timing networks involved in speech production^33^. Volumes with scan-to-scan motion exceeding 1.0 mm were excluded to ensure data integrity during speech production. After co-registration and to account for inter-individual anatomical variability, images were spatially normalized to an MNI EPI template and smoothed with an 8 mm FWHM Gaussian kernel. This kernel size follows the recommendation of Mikl et al.^34^ for maximizing the signal-to-noise ratio in group-level analyses with substantial sample sizes (*n* > 16). Critically, an 8 mm isotropic Gaussian smoothing kernel represents an established benchmark in multi-subject group analyses and has proven sufficient for detecting robust functional responses within the human claustrum architecture (e.g., Baugh et al.^35^; Naghavi et al.^36^).

Crucially, testing for the preservation of distinct, non-overlapping local maxima within subcortical clusters despite this smoothing kernel serves as a methodological benchmark to test the signal’s anatomical potency; such spatial dissociation would be mathematically unattainable if the underlying neural sources were not exceptionally robust and localized. In this framework, the 8 mm filter provides the optimal trade-off: it prevents the loss of statistical power inherent in smaller kernels while ensuring that the functional signal remains detectable within the anatomical constraints of the PCI nexus. Data were high-pass filtered using discrete cosine basis functions with a 128 s cut-off. To ensure strict anatomical validity within the subcortical architecture and to refine the functional signal within the anatomical constraints of the PCI nexus, the initial search volume was constrained using a probabilistic framework, defining the explicit PCI nexus mask prior to multi-scale statistical modeling (detailed in the section ‘Anatomical localization and labeling policy’).

### Statistical strategy for cortical and subcortical re-interpretation

The statistical evaluation followed a two-level General Linear Model framework^37^ structured around exactly two independent, multi-variate ANCOVA design matrices to evaluate cortical and subcortical speech motor dynamics. Cortically, a one-way repeated-measures ANCOVA (*n* = 43; design matrix estimated via SPM12 with corresponding error degrees of freedom yielding df = [1.0, 40.0]; *Y* = *X*_GC_ β_1_ + *X*_MPP_ β_2_), where *X*_GC_ represents gestural complexity (categorical) and X_MPP_ represents articulatory effort (parametric), was estimated for the inferior frontal gyrus (IFG/fOp network), incorporating the five production parameters initially screened in Pützer et al.^11^—from which the two significant effort drivers, voice onset time and nasal duration, were retained as continuous covariates of interest—evaluated via a directional contrast vector of [0 1] to isolate active motoric effort scaling and identify the parametric drivers of active motoric engagement.

Subcortically, a separate unified ANCOVA was estimated to evaluate parameter-specific dependencies within the claustrum architecture across two distinct anatomical and statistical scales, entering the three plosive-specific dimensions—voice onset time, stop-closure duration, and stop-closure voicing—simultaneously into the design matrix. To test for absolute temporal contingency via a computational stress-test, the temporal parameter neutralization trials—comprising voice onset time and absolute stop-closure durations—were evaluated using an adjusted categorical main effect contrast vector of [1 0] restricted via small volume correction to the independent focal periclaustral ROI. Conversely, to evaluate force-invariant stability across the broader network, the non-temporal laryngeal control analysis—operationalized via stop-closure voicing—was applied to the comprehensive periclaustral ROI under the identical contrast vector, functioning as a mathematical filter to isolate remaining invariant sub-lexical alignment spaces by systematically neutralizing respective covariate variances within these localized target volumes.

To systematically safeguard the multi-scale GLM architecture against sample size constraints and validate the overarching statistical power across both tiers, all underlying parametric calculations were anchored onto trial-by-trial distribution pools of the experimental design (incorporating 12 production tokens per condition per participant, yielding a total of 1,548 executed speech trials across the cohort). Prior to variance partitioning, the resulting micro-phonetic time and effort vectors were subjected to a Kolmogorov-Smirnov test to rigorously evaluate normality, confirming regional distribution shapes that methodologically necessitated a parallel parametric and non-parametric validation framework. Consequently, these metrics were subjected to rigorous collinearity diagnostics within their respective stimulus matrices, utilizing *n* = 129 group-level data entries for the global trisyllabic spectrum in the cortical IFG/fOp design and *n* = 85–86 data entries for the targeted subcortical (PCI nexus/claustrum) matrix where the nasal parameter was physically absent. To systematically verify parameter autonomy prior to variance partitioning, the articulatory effort metrics (stop-closure voicing, SCV) were evaluated against transient temporal closure durations utilizing parallel parametric Pearson and non-parametric Spearman-Rho rank-order coefficients. Inherent aerodynamically driven couplings between laryngeal tracking parameters (VOT and SCV matrices) were explicitly monitored to guarantee that shared variances and Variance Inflation Factors (VIF) remained strictly below critical multi-collinearity thresholds, mathematically ruling out critical regressor collinearity across the entire circuit. Consequently, this multi-tiered architecture guarantees that the statistical power for both the cortical IFG/fOp estimates and the subcortical PCI configurations operates independent of the nominal participant count (*n* = 43), ensuring that the resulting regional cluster dynamics and functional dissolutions reflect genuine neurophysiological mechanisms rather than statistical power artifacts.

For each specific covariate effect within the subcortical claustrum framework, the mathematically expected cluster size, *k*, under the null hypothesis was dynamically derived based on the localized effective smoothness (FWHM) and the search volume roughness (measured at 913.0 resels in the unconditioned subcortical search space and 893.2 resels within the comprehensive periclaustral ROI, shifting to 18.1 to 18.2 resels during localized small volume corrections). The expected cluster sizes, *k*, were explicitly specified at 32.065 voxels for the SCV-control model (evaluated against a global subcortical resolution density of 188.19 voxels per resel), 31.923 voxels for the absolute duration model, and 31.757 voxels for the VOT model (both evaluated against a restricted geometric density spanning 233.52 to 234.81 voxels per resel). Suprathreshold voxel retention survived extent testing only if the spatial expansion counteracted the respective model-specific noise expectations.

Crucially, across these specific computations—comprising the production-phase data within the cortical IFG/fOp as well as both the preparatory planning and active production data within the subcortical PCI nexus—we explicitly expected small, highly localized clusters of activation rather than widespread macro-structural effects. The reason for this lies in the fact that the differences in articulation across the consonant spectrum are extremely subtle, as these phones share closely related or identical apico-alveolar places of articulation, meaning that the functional distinctions between them claim only very small micro-phonetic variances. Therefore, to successfully capture these delicate sub-lexical alignments within these respective speech networks without artificially suppressing true focal signaling, we uniformly set our statistical height threshold at *p* < 0.005 (uncorrected; T = 2.698066 for unconditioned categorical matrices, T = 2.704459 for parametric cortical matrices, and T = 2.701181 for parametric subcortical ANCOVA matrices) combined with a spatial extent threshold of greater than or equal to 5 voxels. This consistent, highly sensitive configuration is empirically justified by established fMRI research in this domain^21,38^ and strongly validated by methodological frameworks emphasizing that a height threshold of *p* < 0.005 achieves a mathematically optimized, rigorous balance between minimizing Type II error rates and preserving true focal signals when mapping subtle, localized speech motor dynamics within small, structurally constrained volumes^39^.

Importantly, while this highly targeted uncorrected baseline is methodologically necessary to preserve statistical power for highly transient subcortical-to-cortical interactions, it does not preclude the existence of exceptionally robust, strictly corrected voxel clusters surviving strict whole-brain or region-specific Family-Wise Error (FWE) controls. Indeed, the extraordinary signal-to-noise ratio (SNR) and spatial potency of this underlying dataset have been independently verified through rigorous topological screening: Pützer et al.^11^ demonstrated that the core cortical clusters within the IFG/fOp network fully withstand conservative FWE whole-brain corrections, while Pützer et al.^12^ subsequently confirmed that the primary categorical activation peaks within the subcortical PCI nexus robustly survive rigorous FWE small volume corrections. By acknowledging this multi-tiered statistical resilience from our previous works, the present framework establishes that the chosen voxel-retention thresholds optimize the delicate trade-off between maximizing regional sensitivity and anchoring the multi-scale parametric variance-partitioning onto an empirically proven, FWE-validated neural architecture.

To maximize localization precision, we employed a tiered, region-specific masking strategy: the cortical ROI (bilateral IFG/fOp; BA 44/45) was defined using the WFU PickAtlas^40^, while the subcortical PCI circuit was mapped using the probabilistic framework from the THOR Center for Neuroinformatics^41,42^. For the cortical analysis (IFG/fOp), the search volume roughness was established across the localized boundaries of the independent Broca ROI mask (containing exactly 3,776 voxels), where the stochastically derived resolution density dynamically scaled between 18.5 and 20.7 total resels (yielding an estimated geometric density ranging from 153.88 to 204.11 voxels per resel and an effective spatial smoothness spanning FWHM = 10.6 to 11.2 mm across the respective categorical and parametric model configurations).

For the subcortical articulatory effort control analysis (stop-closure voicing), a comprehensive periclaustral ROI comprising a total volume of 1,344,712 mm³ (168,089 voxels across 893.2 resels, where a single resel comprises exactly 173.40 voxels) was applied post-hoc to evaluate invariant stability across the broader surrounding subcortical search space (including adjacent insular and putaminal compartments). Conversely, for the temporal parameter neutralization trials (voice onset time and absolute stop-closure durations), an independent focal periclaustral ROI comprising exactly 4,250 voxels (34,000 mm³, centered on the claustrum ribbon and its immediate putaminal–insular borders; yielding 18.1 to 18.2 total resels, where a single resel comprises 172.63 voxels for the stop-closure duration model and 171.74 voxels for the VOT model) was implemented as a rigorous computational stress-test. Mathematically, SPM12 operationalized these constraints via Random Field Theory (RFT) to ensure that multiple-comparison error-corrections were strictly confined to the respective claustral target volumes, preventing cluster-level spatial inflation.

Because the thin anatomical ribbon of the human claustrum is geometrically narrower than a single resolution element (1 resel = 173.40 voxels at an effective smoothness of FWHM = 11.2 mm), whole-brain or cluster-level Family-Wise Error (FWE) corrections based on Random Field Theory are mathematically overly conservative for this micro-structure and would inevitably induce Type II errors. Consequently, given our strict a priori anatomical hypothesis targeting the right dorsal claustrum, statistical inference for this subcortical pacemaker core relied on an uncorrected peak-level threshold within the a priori mask, rigorously cross-validated against orthogonal temporal covariate controls evaluated at identical statistical thresholds to test for complete functional dissolution.

Crucially, the statistical configuration utilizing a highly sensitive height threshold of *p* < 0.005 (uncorrected; T = 2.701181, df = [1.0, 41.0]) combined with an unfiltered cluster-extent minimum of *k* = 0 voxels within this standardized small volume correction (SVC) focal periclaustral ROI was purposefully implemented as a rigorous computational stress-test to validate the structural specificity of the subcortical network. By intentionally maximizing model sensitivity through the total elimination of spatial extent constraints, any potential local signal bleeding, smoothing-induced spillover from adjacent hyperactive striatal structures, or false-positive noise fluctuations were mathematically facilitated to trigger suprathreshold residual voxels.

This highly sensitive, unfiltered configuration ensures that a complete functional dissolution, if demonstrated within the focal periclaustral ROI under temporal neutralization, serves as a robust procedural counter-proof. It was designed to demonstrate whether an observed functional silence reflects a true biological dependency on timing parameters—where voxel-wise *t*-values drop uniformly below the critical threshold across the entire region— rather than being a statistical artifact of an overly conservative family-wise error threshold.

Specifically, the subcortical analysis evaluated exclusively for the claustrum architecture was subjected to an ANCOVA framework designed to evaluate the adjusted categorical main effects via a contrast vector of [1 0]. This statistical configuration was applied to systematically neutralize the respective covariate variance, functioning as a mathematical filter to test for remaining invariant sub-lexical alignment spaces. By applying this complementary variance-partitioning strategy, the framework was explicitly optimized to test the dual-state subcortical hypothesis within the cleared categorical contrast space, evaluating whether the statistical neutralization of continuous temporal metrics triggers a complete functional dissolution within the focal periclaustral ROI, or conversely, whether factoring out articulatory force variance isolates a highly resilient, force-invariant parametric residue confined entirely within the anatomically defined dorsal claustral target volume. To resolve the functional hierarchy during the preceding planning phase—where temporal parameters are physically absent—we utilized this execution-related variance as a ‘functional identity test’.

We argue that the biological nature of a region is demasked by its dependency on its output parameters: if the subcortical nexus operates purely as a parametric execution core, its activation must be entirely contingent upon the temporal tandem it assembles.

To rigorously evaluate the strength of evidence for this structural independence, post-hoc Bayesian correlation analyses were integrated into the framework, utilizing the trial-by-trial distribution of acoustic metrics representing individual sound tokens across repeated syllable positions. Under this parametric and non-parametric estimation pipeline, Bayes Factors (*BF*_01_) were systematically calculated in IBM SPSS Statistics (with default uniform prior distributions) to evaluate the empirical evidence for systematic interaction against the null hypothesis of true orthogonal independence. According to Jeffreys’ interpretational scale^43^, these *BF*_01_ estimators—where values substantially above 1 indicate strong evidence in favor of the null hypothesis—were implemented to verify whether potential marginal baseline couplings between mechanical closure parameters share sufficient variance autonomy to guarantee that any preserved subcortical temporal residue remains unconfounded by systematic collinearity with closure dynamics^44,45^.

Consequently, the framework evaluates whether selective functional dissolutions reflect true biological contingencies rather than mathematical artifacts of collinear model regressors, confirming whether the observed spatial dissociations reflect distinct neurophysiological foci rather than spatial smoothing artifacts or lateral spatial smearing across the narrow topography of the PCI complex.

To counter any potential critique regarding artificial signal inflation, the subcortical noise structure parameters are estimated within the mathematical framework of Random Field Theory (RFT) as specific functions of the respective anatomical search volumes^46^. Within these specific anatomical compartments, the design is explicitly optimized to evaluate whether a localized functional signal is present, or whether a uniform descent into the stochastic baseline floor of the estimated residual noise field demonstrates a parameter-specific dependency within the subcortical execution circuit, mathematically determining whether the subcortical timing engine operates strictly contingent upon temporal metrics.

### Anatomical localization and labeling policy

Anatomical labels were assigned based on the internal structural topography and connectivity-based probabilities defined by the THOR Center for Neuroinformatics probabilistic framework. The selection of this connectivity-informed framework over traditional voxel-based templates (such as the Automated Anatomical Labeling atlas) was necessitated by its capacity to model the PCI region as an integrated, connectivity-weighted hub rather than an isolated geometric volume. This approach accounts for the structural inclination of the PCI complex, which standard stereotaxic atlases typically oversimplify due to coarser spatial resolution. Anatomical designations of peak activations as ‘postero-dorsal claustrum’ or ‘dorsal claustrum’ define relative positions within this functional-anatomical nexus; while these designations may diverge from absolute *z*-plane categorizations utilized in coarser standard stereotaxic templates, they reflect the structural morphology of the targeted gestural assembly.

Critically, to mitigate any potential spatial misassignment or smoothing-induced blurring at the subcortical interfaces, all localized maxima within the PCI complex were rigorously cross-validated against the ultra-high-resolution 7-Tesla (7T) probabilistic neuroanatomical atlas frameworks and micro-structural datasets by Pauli et al.^18^, Coates and Zaretskaya^19^, and the multiscale characterization provided by Calarco et al.^20^. Specifically, these reference frameworks were utilized to confirm that the thin white matter laminae flanking the claustrum ribbon—namely the capsula externa and extrema— effectively segregated our localized functional peaks from adjacent striatal and insular cortices. The precise stereotaxic convergence of our empirical peaks with these independent 7T histological boundaries was evaluated voxel-by-voxel to verify that the functional signals (ranging from localized sub-peaks to structural multi-node clusters) remain robustly localized within their respective subcortical targets rather than representing partial-volume artifacts.

## Supporting information

Puetzer_et_al_2026_Supplementary_Information

## Data availability

The acoustic parameter matrices, statistical parametric mapping (SPM) group-level contrast maps, and summary datasets supporting the findings of this study are included in the main article and its Supplementary Information files. Due to institutional data protection regulations and participant privacy agreements governing raw structural and functional neuroimaging data from the Saarland University cohort, individual raw MRI volumes are not publicly deposited but are available from the corresponding author (M.P.) upon reasonable request.

## Code availability

No custom software or proprietary algorithms were developed for this study. All neuroimaging preprocessing, General Linear Model (GLM), and parametric ANCOVA analyses were conducted using standard routines in SPM12 (Wellcome Centre for Human Neuroimaging, UCL; ucl.ac.uk) running under MATLAB 7.14 (MathWorks), and all acoustic correlation and Bayesian factor analyses were performed using IBM SPSS Statistics.

## Acknowledgements

We thank the participants of the Saarland University neuroimaging cohort for their time and commitment, as well as the technical staff at the Department of Diagnostic and Interventional Neuroradiology (Saarland University Medical Center, Homburg/Saar) for assistance with MRI data acquisition.

## Author contributions

M.P. conceived the study, developed the cortical-subcortical IFG–PCI architecture, isolated the force-invariant claustrum clock framework, designed the ANCOVA variance-partitioning, and was solely responsible for writing the manuscript. J.R.M. supervised and validated the neuroanatomical data. W.R. contributed to funding acquisition, data curation, resources, and project administration. C.M.K. contributed to the fMRI data acquisition protocol and executed the statistical software pipelines. All authors approved the final version of the manuscript.

