## Supplementary material for "A cortico-subcortical architecture for human speech: how the claustrum operates as a force-invariant temporal clock": Puetzer_et_al_2026_Supplementary_Information

Prof. Dr. Dr. Manfred Pützer
Saarland University / University of Duisburg-Essen
Phone: +49 170 3823934
E-mail: puetzer@coli.uni-saarland.de

### 1. Supplementary results

#### 1.1 Model-specific spatial smoothness parameterizations

For the cortical and subcortical speech motor networks, the stochastically derived residual noise fields were computed by SPM12 via Random Field Theory (RFT). The analysis models characterized the effective group-level resolution width with an effective spatial smoothness of FWHM = 10.8, 10.7, 10.7 mm within the unconditioned, purely categorical cortical IFG/fOp planning architecture. Crucially, upon incorporating the continuous parameterization of motor execution effort, the dynamic covariate tracking for the parametric voice onset time framework adjusted the local noise field variance to an effective smoothness of exactly FWHM = 11.2, 11.1, 11.0 mm across the independent Broca ROI mask (Volume: 30,208 $mm^3$ = 3,776 voxels across 18.5 resels). Subcortically, this spatial behavior shifted dynamically to a range between FWHM = 11.2, 11.1, 10.9 mm and FWHM = 11.2, 11.2, 11.1 mm across the respective subcortical models during the localized claustral volume corrections.

#### 1.2 Detailed cluster extensions, sub-maxima, and volume smoothness inside the IFG/fOp

Within the [na] > [da] task configuration, the local sub-maxima and right-hemispheric cluster expansions omitted from the primary text to comply with word count restrictions are localized as follows: the primary left-hemispheric planning cluster ($k = 100$) contained a secondary structural sub-maximum localized at MNI [–34, 32, 14] ($z = 3.24$). Concurrently, the right-hemispheric expansions were governed by an extended 71-voxel cluster centered at MNI [44, 36, 0] ($z = 3.44$), featuring a distinct adjacent activation peak within the same structural compartment at MNI [56, 30, 8] ($z$ = 2.65). Additional independent right-hemispheric focal nodes were isolated as separate clusters at MNI [40, 32, 14] ($z$ = 3.15, $k$ = 42) and MNI [42, 12, 24] ($z$ = 3.08, $k$ = 7).

Within the plosive [ta] > [da] contrast architecture, the underlying multi-node sub-maxima and secondary clusters comprise: a right-hemispheric sub-maximum at MNI [38, 36, 10] ($z$ = 2.68) contained within the main 72-voxel planning cluster, a left-hemispheric sub-maximum at MNI [–38, 32, 26] ($z$ = 3.19) embedded within the main 94-voxel planning framework, and a separate satellite cluster of 5 voxels isolated at MNI [50, 42, 8] ($z$ = 2.92; Supplementary Fig. S11; Table 1a).

The underlying effective estimation volume smoothness parameters dynamically computed by the SPM12 Random Field Theory (RFT) engine for these respective cortical models measured exactly: FWHM = 10.8, 10.7, 10.7 mm for the [na] > [ta] contrast matrix; FWHM = 10.8, 10.7, 10.6 mm for the [na] > [da] contrast matrix; and FWHM = 11.2, 11.1, 11.0 mm for the plosive [ta] > [da] contrast configuration.

#### 2. Supplementary discussion

##### 2.1 Extended model abstraction and methodological framework

Contemporary computational architectures of speech production, such as the Gradient Order DIVA (GODIVA) framework or classical dual-stream models, traditionally map topographical nodes as static anatomical regions dedicated to phonological planning. Parametric variance-partitioning fundamentally refines these frameworks by resolving internal mechanistic hierarchies that conventional macro-mapping fails to capture. By combining advanced instrumental phonetics with high-resolution functional neuroimaging, this approach directly links acoustic fine-structures to discrete neural substrates across segregated cortical and subcortical layers.

To establish this computational framework, we build upon a three-stage research trajectory. Conceptually, the programmatic integration of central neuroimaging with peripheral glottal and supraglottal instrumental dynamics—explicitly targeting the functional and dysfunctional output synchronization of the larynx, tongue, and velum—was originally outlined in our early neurophonetic work[47,48]. Building on those foundations, Pützer et al.[11] first implemented an ANCOVA framework on speech production datasets to isolate functional activation profiles tied to explicit physiological execution demands, demonstrating that voice onset time (VOT) and a nasal covariate mapped to parameter-specific effort clusters, while the remaining suprathreshold activation within the IFG (BA 44/45) was operationally associated with execution-phase gestural complexity. The present study advances this paradigm in two decisive steps: it re-interprets that invariant cortical IFG residue as the underlying pre-motor planning architecture, and extends parametric ANCOVA variance partitioning to the subcortical PCI nexus to isolate time-contingent execution gating within the claustrum.

Utilizing the highly reproducible cluster configurations at the identical stereotaxic peak of MNI [–30, 34, 4], probabilistic cytoarchitectonic mapping locates this activation within the ventral portion of Brodmann area 44 (pars opercularis) at the transition to the frontal operculum (fOp). Rather than attributing this node solely to cortical surface landmarks, this regional core is formally conceptualized and interpreted in the present framework as part of the functional left IFG/fOp network, representing the pure, effort-free phonological planning core. Anatomical validation confirms that this remaining activation functions as an autonomous core framework, proving that the abstract structural blueprint of human speech is fully assembled and buffered within this cortical staging area independent of peripheral motor workloads and before any subcortical temporal gating begins.

This functional assignment aligns directly with recent connectomic and direct electrical stimulation frameworks characterizing the pars opercularis and frontal operculum not as simple motor effectors, but as integrative hubs dedicated to phonological buffering and sequencing prior to downstream subcortical transmission[49], as well as clinical lesion evidence distinguishing this higher-order praxic planning territory from posterior opercular (BA 6) and corticobulbar 'low-level' motor execution systems[50].

To formally exclude any potential spatial cross-contamination or smoothing-induced signal spillover between this cortical planning core and the adjacent PCI nexus, the exact spatial relationship between their respective local activation maxima was evaluated against Random Field Theory (RFT) boundaries. The real Euclidean distance between the cortical left IFG peak at MNI [–30, 34, 4] and the subcortical left PCI peak at MNI [–30, 0, 16] measures exactly 36.06 mm (36.1 mm rounded). Given that the effective group-level smoothness dynamically computed by the SPM12 RFT engine is strictly bounded at an FWHM of approximately 11 mm (ranging from 10.7 to 11.2 mm across stages), this spatial separation exceeds three times the effective filter width. According to Gaussian signal propagation, any physical voxel-to-voxel spillover across this spatial extent is mathematically negligible, validating that the cortical planning core and the subcortical matrix represent structurally independent computation compartments.

This functional independence of the cortical planning core is further illuminated by the precise quantitative configuration of its cluster sizes at the identical stereotaxic peak of MNI [–30, 34, 4], which directly reflects the relative computational load of categorical gestural planning. When evaluating the overarching global activation matrix, the residual voxel counts function as a sensitive biometric for the remaining coordinative demands after the parametric effort variance has been accounted for. Specifically, the complex-versus-intermediate contrast [na] > [ta] yields a highly localized cluster of only 25 voxels ($p_{\text{peak}}$-FWE = 0.025; Supplementary Fig. S2), whereas the complex-versus-simple contrast [na] > [da] expands to a substantial cluster of 100 voxels ($p_{\text{peak}}$-FWE = 0.008; Supplementary Fig. S3).

This asymmetric voxel retention provides robust empirical validation for the differential articulatory proximity of the contrast syllables. In the [na] > [ta] subtraction, the residual activation is strictly bounded because the intermediate baseline ([ta]) already demands a highly specific, active neural command sequence. To execute the [ta]-syllables, the coordination of both vocal-fold abduction and adduction with the supraglottal apico-alveolar closure-release cycle is required. Moreover, a well-defined aspiration phase (VOT) must be coordinated with this apico-alveolar closure-release cycle. Because [ta] actively recruits these extensive motor resources, the subtraction leaves only a minimal categorical residue of 25 voxels.

Conversely, the emergence of 100 voxels in the [na] > [da] contrast demonstrates that the brain expends significantly less specific coordinative energy on the simple baseline ([da]). The oral closure is not exactly synchronized with the glottal opening. Thus, the production pattern for the plosive [d] is generally defined by more voicing during the stop closure (voice perseveration stemming from the previous vowel) and by a very small VOT because of the intervocalic position of the plosive in the syllable-repetition of ['dadada]. This position leads to an incomplete abduction activity of the vocal folds during production. Consequently, an approximate production pattern for the plosive [d] can be assumed. Because the glottal–supraglottal transition for [da] requires minimal active neural regulation, the subtraction profile leaves the overarching gestural complexity of the nasal unattenuated. Unraveling this mechanical distribution proves that the expansion from 25 to 100 voxels at the identical left IFG coordinate does not indicate a spatial shift, but rather maps the computational economy of the cortical staging area, mathematically confirming that the remaining activation scales inversely with the coordinative effort of the baseline contrast partner, expanding significantly when a low-complexity baseline contrast partner minimizes feature subtraction within this ventral opercular staging area.

#### 2.2 Extended statistical validations and subcortical loop specificity

While the cortical architecture integrates categorical planning contrasts with parametric [0 1] effort modeling—acting as a dynamic scaling engine within the IFG/fOp that maintains structural blueprint integrity independent of peripheral motor variance—the subcortical matrix evaluates parameter dependency within the active production network via a targeted analysis of covariance

(ANCOVA) framework applied directly to the speech production data across dual claustral search volumes—the 4,250-voxel independent focal periclaustral ROI (34,000 $mm^3$, centered bilaterally on the claustrum ribbon—encompassing the claustrum proper and its immediate putaminal–insular interfaces[12] around our empirical claustral foci at MNI and [34, 10, –4]; 18.1 to 18.2 resels) and the 893.2-resel comprehensive periclaustral ROI—at an absolute subcortical height threshold of $t = 2.701181$, df =, $p_{unc} < 0.005$ (see Section 2.5.1 for the full variance-partitioning and noise-reduction breakdown).

Crucially, because SPM12 evaluates voxel-wise height thresholds ($t = 2.698066$ for categorical contrasts and $t = 2.701181$ for ANCOVA models; $p_{unc} < 0.005$) independently of search volume size, deploying the extended comprehensive periclaustral ROI (913.0/893.2 resels) to capture distributed preparatory assembly and whole-nexus SCV suppression versus the independent focal periclaustral ROI (18.1–18.2 resels) to probe localized execution monitoring and temporal dissolution yields identical voxel-level $t$- and $z$-statistics across both spatial scales.

#### 2.3 Extended parameter-specific dissociations and artifact controls

##### 2.3.1 The low-complexity baseline ([d])

The production of the voiced plosive [d] requires the precise orchestration of two active articulatory tiers: the glottal tier and the oral tier. Because the glottis remains relatively active in its adducted state throughout the entire syllable cycle, precise inter-tier temporal synchronization is not computationally critical. This lack of active laryngeal suppression allows passive vocal fold vibration to persist into the apico-alveolar stop closure (voice perseveration) until supraglottal oral pressure rises sufficiently, terminating in a brief, low-demand voice onset time phase due to incomplete vocal fold adduction upon release. Consequently, because this vocal tract configuration demands no active laryngeal suppression or high-precision inter-tier timing, this low-complexity syllable requires minimal preparatory gating and places only a negligible baseline load exclusively upon the subcortical clock mechanisms within the claustrum.

##### 2.3.2 The intermediate-complexity framework ([t])

In comparison, producing the unvoiced plosive [t] scales significantly in spatiotemporal complexity, requiring heightened, millisecond-precise coordination between the glottal and oral tiers. Supraglottal oral closure must be precisely synchronized with active glottal opening via a deliberate feedforward command to fully abduct the vocal folds and actively suppress voicing throughout the stop closure.

On a network level, while the cortical layers maintain balanced bilateral recruitment, the categorical contrast [ta] > [da] during active execution reveals a highly lateralized subcortical loop. While the left posterior putamen ($z = 2.82$) drives the raw motoric execution of the plosive production, the right-hemispheric nodes of the PCI nexus form a conjoined evaluative cluster encompassing both the right anterior insula ($z = 3.08$) and the right claustrum ($z = 2.88$). Within this baseline architecture, the right anterior insula processes the somatosensory and interoceptive feedback of the rising intraoral pressure. Crucially, when mathematically isolating the continuous variance of this laryngeal–phonatory–articulatory force via our production-phase ANCOVA, a focal 20-voxel residue selectively persists within the right dorsal claustrum ribbon under stop-closure voicing (SCV) control at MNI [32, 0, 12] ($t = 3.62$, $z = 3.35$). The survival of this 20-voxel cluster under covariate exclusion empirically substantiates the exact functional role of this claustral residue: it does not act as a continuous parametric tracking engine—or a metabolic "gas pedal"—that scales its firing rates up and down with fluid mechanical changes in peripheral force. Because a continuous linear modulation of low-level muscle force or articulatory effort would have caused the ANCOVA filter to fully absorb the signal, the resilience of these 20 voxels demonstrates that the claustrum operates fundamentally as a discrete, binary gating switch (ON/OFF).

Its precise computational task, after isolating the raw biomechanical effort, is pure micro-temporal monitoring and online sensorimotor gating. Crucially, while classic cognitive conceptualizations by Crick and Koch[13] and neurocomputational models by Goll et al.[14] have traditionally defined the claustrum as a global hub for cross-modal sensory alignment and attentional gating, our data demonstrate that these foundational filtering mechanisms are highly specialized and encapsulated within the domain of human speech motor control to function as an independent, encapsulated temporal clock. Unlike stop closure—and unlike VOT, which acts as a continuous bioenergetic effort driver in the cortical IFG/fOp network while operating strictly as a chronometric interval within the subcortical claustrum—SCV captures the glottal–aerodynamic force profile from F1 offset to the cessation of glottal periodicity within the occlusion phase—contrasting active vocal-fold abduction and devoicing in [t] against passive voice perseveration against a rising intraoral air-pressure gradient in [d].

Operating as a discrete binary gating switch, the 20-voxel dorsal claustral residue remains fundamentally invariant to these variations in laryngeal–aerodynamic force. Instead, it functions as a force-independent chronometric engine at MNI [32, 0, 12] that precisely aligns the timing of glottal abduction–adduction with supraglottal closure–release transitions to guarantee millisecond-accurate aerodynamic control during active speech execution.

##### 2.3.3 The high-complexity framework ([n])

Finally, the production of the nasal consonant [n] represents the highest tier of structural complexity by introducing a third active articulatory tier: the velar/nasal tier. The timing of the velar alternation must be precisely synchronized with both oral closure and release, while vocal fold vibration is actively maintained via continuous neural commands to sustain the phonatory position under a heavy structural load. This sustained, multi-tier regulatory demand directly accounts for the extensive, bilaterally organized cortical planning residues isolated within our framework, as detailed in Section 2.1. Importantly, while this high-complexity paradigm maps the limits of cortical buffering, our subcortical baseline validations remain strictly restricted to the plosive contrasts ([ta] versus [da]) to directly isolate pure temporal–phonatory–articulatory gating without velar interference. Within this plosive framework, the subcortical "all-or-nothing" collapse under temporal neutralization is no statistical artifact. Under identical statistical thresholds, extracting non-temporal laryngeal force variance leaves this highly specific, robust cluster residue of 20 voxels within the right dorsal claustrum ribbon fully intact. If scanning limitations, local signal-to-noise ratios, or the 8-mm smoothing kernel had caused the VOT and stop-closure duration functional dissolution to absolute zero ($k = 0$ voxels) within the localized 18.1 to 18.2 resels independent focal periclaustral ROI, the SCV map would mirror this global collapse.

The survival of this distinct island—robustly persisting across an extended 893.2-resel subcortical search space—demonstrates that the internal pacemaker mechanism of the claustrum is orthogonally segregated from biomechanical energy expenditure. Much like a mechanical timepiece must remain insulated from external pressure to maintain an accurate cadence, the claustrum isolates the continuous execution metrics from the unspecific force profile of vocalization, stripping away the adjacent insular activation. Consistent with the murine core–shell projection gradients described by Marriott et al.[16], this human functional architecture resolves the computational density required to separate individual acoustic–phonetic variables and guarantee phonetic stability during rapid vocal tract execution.

#### 2.4 High-resolution anatomical convergence and micro-structural mapping

##### 2.4.1 Ultra-high-field validation and atlas alignment

Anatomical validation of the proposed subcortical architecture is independently confirmed by the highly localized convergence of our peak coordinates with 7-Tesla (7T) ground-truth maps. Specifically, the putaminal nodes structurally align with the Pauli et al.[18] probabilistic subcortical atlas, while the isolated claustrum peaks demonstrate precise spatial convergence with the high-resolution histological and functional characterizations provided by Coates and Zaretskaya[19] and Calarco et al.[20]. Furthermore, the application of the probabilistic THORframework successfully preserved this subcortical peak specificity during 3-Tesla processing. By preventing macro-anatomical signal smearing across complex tissue boundaries, this methodological architecture ensures that the structural staging areas remain functionally uncompromised and decoupled from surrounding motor efference.

##### 2.4.2 Resolving the PCI boundaries

Crucially, the preservation of distinct, non-overlapping local maxima despite an 11.2-mm effective FWHM smoothing kernel demonstrates exceptional signal strength and localized metabolic density within the PCI nexus. In computational neuroimaging, such sharp spatial dissociation across adjacent structural compartments is highly improbable without deeply distinct, underlying neural sources. This exceptional resolution successfully dissolves the left dorsal putamen node (MNI [–30, 0, 16], $z = 5.19$) from the adjacent insular cortex, extending directly to the right-hemispheric execution matrix where the anterior insula (MNI [38, 6, 0], $z = 3.08$) and ventral claustrum (MNI [34, 10, –4], $z = 2.88$) form a distinct, conjoined functional hub during active production. While our previous exploratory mapping within this unconditioned production matrix tentatively labeled the active execution hub at MNI [34, 10, –4] as a dorsal claustral component[12], the present parametric variance-partitioning framework achieves the necessary statistical resolution to definitively rectify this anatomical assignment, firmly anchoring this peak within the fluid ventral matrix.

##### 2.4.3 Micro-structural integration and hemispheric bifurcation

Further, the left postero-dorsal claustrum planning peak at

MNI [–26, –18, 8] exhibits sub-voxel convergence with histologically defined 7T auditory–somatosensory integration zones. This hub is structurally reinforced by the extensive left-hemispheric cluster comprising 290 voxels, which unmasks a profound subcortical integration where the left dorsal putamen node forms the primary peak ($z = 5.19$) and directly encompasses the adjacent anterior insula as an embedded sub-peak ($z = 3.17$). In stark contrast to these left-hemispheric preparatory clusters—which form the stable, invariant 358-voxel framework during silent planning—the active production matrix undergoes a hemispheric and structural bifurcation toward right-hemispheric execution monitoring and dorsal claustral timing control (detailed quantitatively in Section 2.5.1).

#### 2.5 Variance partitioning, parameter orthogonality, and computational scaling for BCI translation

##### 2.5.1 Variance partitioning and localized statistical power

To isolate parameter-specific computational scaling within the subcortical production matrix, our covariance framework (ANCOVA) was deployed using an adjusted categorical contrast vector [1 0] to neutralize variance associated with temporal constraints. Upon statistical removal of both voice onset time and absolute stop-closure duration via parametric normalization, the functional signal within the independent focal periclaustral ROI undergoes a complete functional dissolution, leaving exactly 0 suprathreshold voxels (Supplementary Figs. S9 and S10). This total collapse within the claustral compartment under temporal neutralization proves its strict temporal contingency and challenges traditional

GODIVA motor-gating assumptions by demonstrating that this subcortical node possesses no autonomous, non-temporal motor properties during active speech production. Crucially, non-temporal laryngeal control—operationalized via stop-closure voicing (SCV)—withstands this subtraction pipeline. By applying a restrictive, anatomically defined small volume correction (SVC) directly to the comprehensive periclaustral ROI, the local search volume was tightly constrained to 893.2 resels (Supplementary Fig. S8b). This targeted spatial reduction significantly decreased the number of resolvable elements (Resels) relative to the global unmasked subcortical search space (913.0 resels; Supplementary Fig. S5), thereby mathematically minimizing the multiple-comparison penalty.

Crucially, this advanced variance partitioning unmasks a profound intra-anatomical segregation and work-sharing hierarchy within the subcortical network. During unconditioned production, the active execution matrix is driven by a conjoined peripheral loop comprising the left posterior putamen ($z = 2.82$), the right anterior insula ($z = 3.08$), and the right ventral claustrum ($z = 2.88$), which collectively track the continuous biomechanical force, muscular energy expenditure, and fluid vocal tract dynamics of active vocalization. Because these structures operate as continuous parametric tracking engines, partialing out the articulatory effort variance via our ANCOVA filter completely absorbs their variance, causing this entire fluid execution network to functionally vanish. However, this total dissolution of the ventral compartments of the claustrum performs a vital statistical de-masking of the adjacent dorsal architecture. In unconditioned states, the micro-temporal, digital signaling of the dorsal clock is entirely overshadowed and masked by the massive metabolic noise of the surrounding peripheral motor execution. By systematically stripping away this dominant insular and ventral motor noise from the model, our ANCOVA achieves a dramatic reduction in error variance. This targeted elimination of background noise markedly increases the localized post-filter statistical power. Consequently, the remaining signal structurally emerges from the background as a highly resilient, force-invariant 20-voxel execution residue ($z = 3.35$), confined exclusively within the dense right dorsal claustrum ribbon at MNI [32, 0, 12] (Supplementary Figs. S8a and S8b).

The robust survival of this island across an extended 893.2-resel search space under localized circuit correction confirms that the claustrum possesses a dual-state architecture: while its ventral shell is dynamically coupled to fluid physical execution metrics, the isolated dorsal core acts as an orthogonally segregated, force-independent binary timing gate (ON/OFF) dedicated to pure chronological synchronization.

Critically, the moderate physiological coupling observed between voice onset time (VOT) and stop-closure voicing (SCV) across acoustic trials (Pearson’s $r = -0.566$ to $-0.499$, $p < 0.001$; $R^2 \approx 0.32$; Supplementary Table S3) reflects natural laryngeal–supraglottal aerodynamics rather than destabilizing model collinearity. Regression and Bayesian diagnostics confirm that mechanical closure duration (Verschluss_mean) remains strictly orthogonal to laryngeal effort (Stim_Ver_mean; Pearson’s $r = -0.108$ to $-0.005$, $p \geq 0.324$; Spearman’s $\rho = -0.241$ to $-0.135$, $R^2 < 0.06$; VIF $< 2.0$; $BF_{01} = 3.12$ to $8.45$; Supplementary Tables S3 and S4), ensuring that the selective demasking of the 20-voxel right dorsal claustrum residue at MNI [32, 0, 12] ($z = 3.35$) under SCV control reflects genuine neurophysiological specialization rather than regressor collinearity.

Crucially, this statistical segregation also resolves why the identical acoustic parameter (VOT) acts as a continuous effort driver in the cortical IFG/fOp network while operating strictly as a temporal neutralization variable within the dorsal claustrum. Physiologically, this hierarchical divergence reflects how the brain partitions distinct mechanical demands of the same articulatory gesture across network levels. During the VOT interval (spanning from supraglottal burst release to the onset of vocal fold vibration), the speech motor system must actively sustain glottal abduction via posterior cricoarytenoid contraction against transglottal airflow while regulating subglottal pressure for aspiration before executing rapid vocal fold adduction. Within the cortical IFG/fOp network, BOLD signal scaling tracks this continuous bioenergetic and neuromuscular work required to maintain glottal aperture and aerodynamic drive. Conversely, the dorsal claustrum disregards this energetic expenditure and evaluates VOT purely as a chronometric switching window—governing the exact millisecond alignment between oral release and laryngeal voicing onset—which explains why neutralizing VOT variance extinguishes claustral activation whereas removing laryngeal force variance (SCV) leaves the dorsal pacemaker unperturbed.

##### 2.5.2 Neurocomputational blueprints for BCI translation

Rather than processing raw phonatory or articulatory energy, the resilient 20-voxel dorsal claustral residue at MNI [32, 0, 12] operates as the core chronometric timing engine that actively synchronizes laryngeal voicing onset and offset boundaries relative to upper vocal tract occlusions, guaranteeing millisecond-precise aerodynamic control. By defining the exact stereotaxic boundaries of preserved cortical planning zones (MNI [–30, 34, 4]; MNI [–38, 34, 18]; MNI [44, 30, 16]) and mapping the corresponding effort-scaling engine via the positive contrast vector [0 1] (MNI [–40, 20, 28]), while isolating them from this time-contingent dorsal claustral gate via the contrast vector [1 0] (MNI [32, 0, 12]), these data provide a quantitative coordinate blueprint. Integrating these segregated cortical planning targets with subcortical chronometric gating channels offers a principled translational pathway for next-generation speech neuroprosthetics to overcome the temporal limitations of purely cortico-centric target decoding.

#### 2.6 Methodological diffusion limitations and future structural tractography validations

While the present functional fMRI-ANCOVA framework and connectivity-informed THOR-topographing demonstrate a highly specialized operational segregation within the human claustral matrix, we acknowledge the inherent limits of non-invasive blood-oxygen-level-dependent (BOLD) neuroimaging in directly mapping structural connectivity profiles. Due to the extreme anatomical constraints of the narrow claustrum ribbon—flanked immediately by the high-density crossing fiber pathways of the capsula externa and extrema—standard diffusion tensor imaging (DTI) trajectories face severe resolution and partial-volume limitations within the 3.0-Tesla regime.

Unraveling this connectivity shows that while our multi-scale parametric variance-partitioning isolates an independent, force-invariant functional core, future high-resolution structural investigations—specifically utilizing ultra-high-field multi-shell diffusion tractography or ex-vivo histological tract-tracing—will be required to physically verify the precise axonal trajectories connecting these segregated dorsal and ventral sub-compartments to their respective cortical perisylvian speech motor targets.

#### 3. Supplementary tables

##### 3.1 Supplementary Table S1 | ANCOVA results and functional residues of articulatory effort.

Analysis of covariance utilizing micro-phonetic parameters as continuous parametric regressors to map real-time neural recruitment. Cluster-level coordinates and maximum sub-peaks are thresholded at $p_{unc} < 0.005$, with an extent threshold of $k \geq 5$ voxels. Refer to the Methods section for complete statistical estimation parameters; data adapted from Pützer et al.[11].

| Contrast | Covariate | $k$ voxels | Side | $x$ | $y$ | $z$ | $z$-max | $p$-value |
| --- | --- | --- | --- | --- | --- | --- | --- | --- |
| Intermediate vs. low [ta] > [da] | VOT | 179 | L | –40 | 20 | 28 | 3.75 | **0.033*** |
| | | – | L | –48 | 22 | 30 | 3.71 | 0.001 |
| | | – | L | –52 | 14 | 30 | 2.85 | 0.002 |
| | | 26 | R | 56 | 22 | 30 | 3.33 | 0.001 |
| Advanced vs. intermediate [na] > [ta] | Nasal | 48 | L | –48 | 44 | 2 | 3.37 | 0.001 |
| | | 9 | R | 54 | 30 | 30 | 2.89 | 0.002 |
| | | 5 | R | 38 | 28 | 8 | 2.70 | 0.003 |
| Advanced vs. low [na] > [da] | Nasal | 89 | L | –46 | 44 | 8 | 3.29 | 0.001 |
| | | 8 | L | –50 | 28 | 28 | 2.86 | 0.002 |
| | | 40 | R | 54 | 28 | 28 | 3.16 | 0.001 |
| | | – | R | 48 | 38 | 26 | 3.03 | 0.001 |

Notes: The asterisk (*) denotes that the $p$-value for the primary left-hemispheric Brodmann area 44 cluster (ventral pars opercularis / fOp transition zone; $k = 179$) is FWE-corrected on the cluster level utilizing a small volume correction (SVC) for the independent Broca ROI (Supplementary Fig. S4). All other listed values refer to voxel-level thresholds surviving uncorrected ($p_{unc} < 0.005$) within the localized search space as detailed in the Methods section.

#### 3.2 Supplementary Table S2 | Acoustic quantification of durational parameters.

Mean duration and standard deviation (in parentheses) for subphonetic parameters in milliseconds (ms) across complexity conditions. All parameters showed significant differences by condition ($p < 0.05$, one-way repeated-measures ANOVA). Data adapted from Pützer et al.[11] to serve as the behavioral foundation for the parametric fMRI ANCOVA modeling. Refer to the Methods section for complete behavioral acquisition criteria.

| Condition | Target | Stop-closure voicing | Stop closure | VOT | Nasal | Vowel |
| --- | --- | --- | --- | --- | --- | --- |
| Simple | [da] | 32.93 (15.78) | 60.22 (20.70) | 20.52 (6.63) | – | 201.65 (50.29) |
| Intermediate | [ta] | 13.94 (5.68) | 69.86 (21.85) | 59.52 (13.46) | – | 171.15 (52.99) |
| Complex | [na] | – | – | – | 220.29 (40.81) | 235.10 (54.12) |

Notes: VOT = voice onset time. All continuous predictors were extracted outside the scanner environment to provide a multiparametric, behaviorally grounded predictor matrix for the subsequently evaluated functional neuroimaging datasets as detailed in the Methods section.

#### 3.3 Supplementary Table S3 | Parametric independence and coupling of acoustic phonetic parameters.

Bivariate correlation matrix for temporal, phonatory, and articulatory covariates. Parametric Pearson correlation coefficients ($r$) calculated across all acoustic trial metrics ($n$ = 85–86 sound tokens). Stop-closure voicing (SCV;

Stim_Ver_mean) correlates with stop-closure duration (Verschluss_mean): $r = -0.005$ to $-0.108$ (all $p \geq 0.324$). Voice onset time (VOT_mean) correlates with SCV: $r = -0.577$ to $-0.499$ (all $p < 0.001$). All coefficients $r < 0.70$. ** $p < 0.01$; * $p < 0.05$.

**Korrelationen**

| | | VOT1_mean | VOT2_mean | VOT3_mean | Verschluss2_mean | Stim_Ver3_mean | Stim_Ver2_mean | Verschluss3_mean |
|---|---|---|---|---|---|---|---|---|
| VOT1_mean | Pearson-Korrelation | 1 | ,917** | ,924** | ,241* | -,499** | -,510** | ,088 |
| | Sig. (2-seitig) | | <,001 | <,001 | ,025 | <,001 | <,001 | ,421 |
| | N | 86 | 86 | 86 | 86 | 86 | 85 | 86 |
| VOT2_mean | Pearson-Korrelation | ,917** | 1 | ,907** | ,351** | -,530** | -,518** | ,180 |
| | Sig. (2-seitig) | <,001 | | <,001 | <,001 | <,001 | <,001 | ,097 |
| | N | 86 | 86 | 86 | 86 | 86 | 85 | 86 |
| VOT3_mean | Pearson-Korrelation | ,924** | ,907** | 1 | ,245* | -,577** | -,566** | ,096 |
| | Sig. (2-seitig) | <,001 | <,001 | | ,023 | <,001 | <,001 | ,381 |
| | N | 86 | 86 | 86 | 86 | 86 | 85 | 86 |
| Verschluss2_mean | Pearson-Korrelation | ,241* | ,351** | ,245* | 1 | -,108 | -,005 | ,840** |
| | Sig. (2-seitig) | ,025 | <,001 | ,023 | | ,324 | ,963 | <,001 |
| | N | 86 | 86 | 86 | 86 | 86 | 85 | 86 |
| Stim_Ver3_mean | Pearson-Korrelation | -,499** | -,530** | -,577** | -,108 | 1 | ,909** | -,060 |
| | Sig. (2-seitig) | <,001 | <,001 | <,001 | ,324 | | <,001 | ,580 |
| | N | 86 | 86 | 86 | 86 | 86 | 85 | 86 |
| Stim_Ver2_mean | Pearson-Korrelation | -,510** | -,518** | -,566** | -,005 | ,909** | 1 | -,024 |
| | Sig. (2-seitig) | <,001 | <,001 | <,001 | ,963 | <,001 | | ,829 |
| | N | 85 | 85 | 85 | 85 | 85 | 85 | 85 |
| Verschluss3_mean | Pearson-Korrelation | ,088 | ,180 | ,096 | ,840** | -,060 | -,024 | 1 |
| | Sig. (2-seitig) | ,421 | ,097 | ,381 | <,001 | ,580 | ,829 | |
| | N | 86 | 86 | 86 | 86 | 86 | 85 | 86 |

**. Die Korrelation ist auf dem Niveau von 0,01 (2-seitig) signifikant.

*. Die Korrelation ist auf dem Niveau von 0,05 (2-seitig) signifikant.

Note on parameter orthogonality: For the comprehensive mathematical evaluation of the $R^2$ and Bayes Factor ($BF_{01}$) calculations derived from these correlation matrices, please refer to the detailed breakdown in Supplementary discussion Section 2.5.1.

##### 3.4 Supplementary Table S4 | Non-parametric independence and monotonic coupling of acoustic phonetic parameters.

Bivariate correlation matrix. Non-parametric Spearman-rho coefficients (rho) calculated across all acoustic trial metrics ($n$ = 85–86 sound tokens). SCV (Stim_Ver_mean) correlates with stop-closure duration (Verschluss_mean): $\rho = -0.241$ to $-0.135$. Baseline coupling between

Verschluss2_mean and Stim_Ver3_mean*:* $\rho = -0.241$, $p = 0.025$ ($R^2 = 5.8\%$). VOT_mean correlates with SCV: $\rho = -0.678$ to $-0.572$ (all $p < 0.001$). All coefficients $\rho < 0.70$; ** $p < 0.01$; * $p < 0.05$.

**Korrelationen**

| | | | VOT1_mean | VOT2_mean | VOT3_mean | Verschluss2_mean | Stim_Ver3_mean | Stim_Ver2_mean | Verschluss3_mean |
|---|---|---|---|---|---|---|---|---|---|
| Spearman-Rho | VOT1_mean | Korrelationskoeffizient | 1,000 | ,900** | ,895** | ,283** | -,572** | -,605** | ,127 |
| | | Sig. (2-seitig) | . | <,001 | <,001 | ,008 | <,001 | <,001 | ,245 |
| | | N | 86 | 86 | 86 | 86 | 86 | 85 | 86 |
| | VOT2_mean | Korrelationskoeffizient | ,900** | 1,000 | ,888** | ,431** | -,647** | -,643** | ,293** |
| | | Sig. (2-seitig) | <,001 | . | <,001 | <,001 | <,001 | <,001 | ,006 |
| | | N | 86 | 86 | 86 | 86 | 86 | 85 | 86 |
| | VOT3_mean | Korrelationskoeffizient | ,895** | ,888** | 1,000 | ,278** | -,677** | -,678** | ,161 |
| | | Sig. (2-seitig) | <,001 | <,001 | . | ,009 | <,001 | <,001 | ,139 |
| | | N | 86 | 86 | 86 | 86 | 86 | 85 | 86 |
| | Verschluss2_mean | Korrelationskoeffizient | ,283** | ,431** | ,278** | 1,000 | -,241* | -,148 | ,823** |
| | | Sig. (2-seitig) | ,008 | <,001 | ,009 | . | ,025 | ,177 | <,001 |
| | | N | 86 | 86 | 86 | 86 | 86 | 85 | 86 |
| | Stim_Ver3_mean | Korrelationskoeffizient | -,572** | -,647** | -,677** | -,241* | 1,000 | ,882** | -,191 |
| | | Sig. (2-seitig) | <,001 | <,001 | <,001 | ,025 | . | <,001 | ,078 |
| | | N | 86 | 86 | 86 | 86 | 86 | 85 | 86 |
| | Stim_Ver2_mean | Korrelationskoeffizient | -,605** | -,643** | -,678** | -,148 | ,882** | 1,000 | -,135 |
| | | Sig. (2-seitig) | <,001 | <,001 | <,001 | ,177 | <,001 | . | ,219 |
| | | N | 85 | 85 | 85 | 85 | 85 | 85 | 85 |
| | Verschluss3_mean | Korrelationskoeffizient | ,127 | ,293** | ,161 | ,823** | -,191 | -,135 | 1,000 |
| | | Sig. (2-seitig) | ,245 | ,006 | ,139 | <,001 | ,078 | ,219 | . |
| | | N | 86 | 86 | 86 | 86 | 86 | 85 | 86 |

**. Die Korrelation ist auf dem 0,01 Niveau signifikant (zweiseitig).

*. Die Korrelation ist auf dem 0,05 Niveau signifikant (zweiseitig).

Note on parameter orthogonality**:** For the comprehensive mathematical evaluation of the $R^2$ and Bayes Factor ($BF_{01}$) calculations derived from these correlation matrices**,** please refer to the detailed breakdown in Supplementary discussion Section 2.5.1.

### 4. Supplementary figures

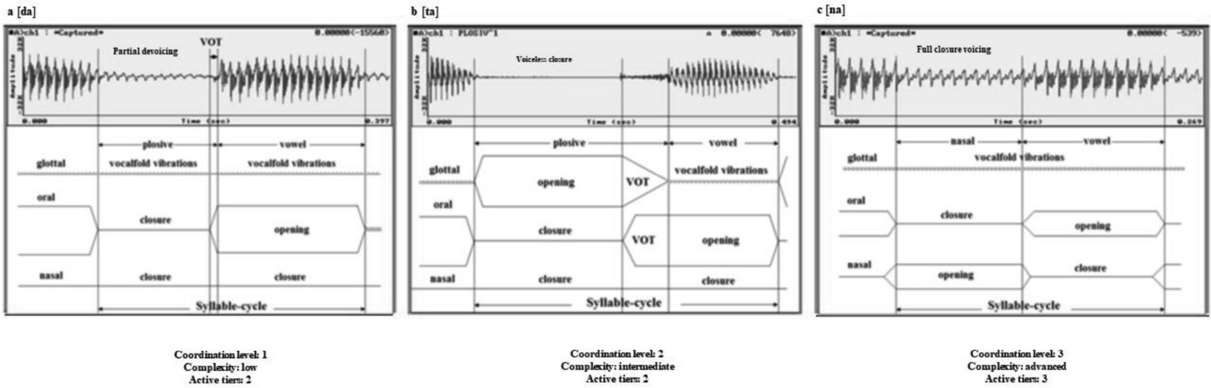


#### 4.1 Supplementary Figure S1 | Articulator-specific gestural scores and acoustic structures.

**a** Low-complexity syllable [da] (Coordination level 1; two active tiers) showing partial devoicing and minimal voice onset time (VOT).

**b** Intermediate-complexity syllable [ta] (Coordination level 2; two active tiers) requiring precise glottal abduction-adduction synchronized with apico-alveolar closure, yielding a voiceless closure and prolonged VOT.

**c** Advanced-complexity syllable [na] (Coordination level 3; three active tiers) showing full closure voicing, requiring sustained glottal vibration combined with velar alternation (nasal tier) and oral occlusion.

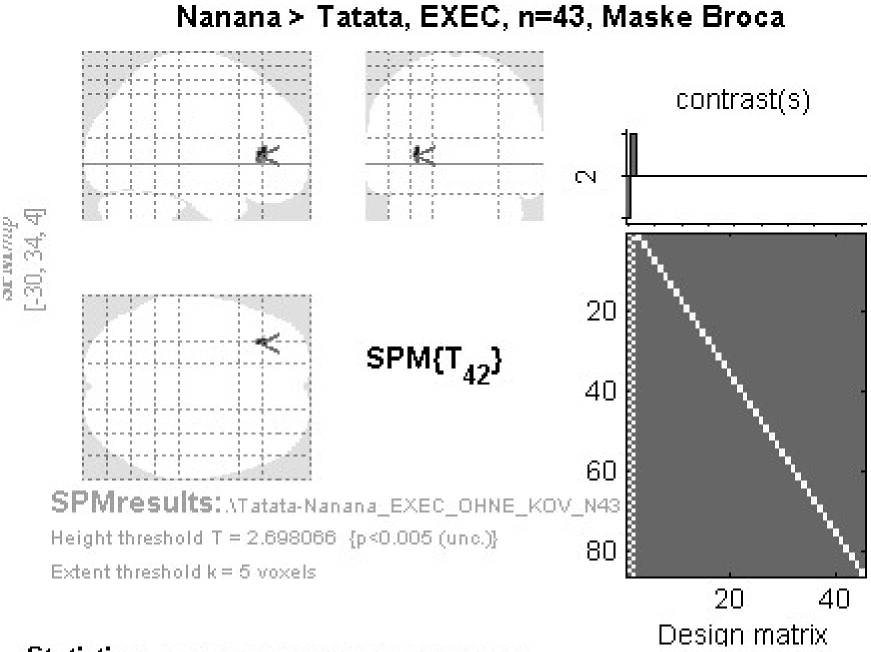


**Statistics:** *p-values adjusted for search volume*

| set-level | | cluster-level | | | | peak-level | | | | | mm mm mm | | |
|---|---|---|---|---|---|---|---|---|---|---|---|---|---|
| $p$ | $c$ | | | | | $p_{FWE-corr}$ | $p_{FDR-corr}$ | $T$ | $(Z_{\equiv})$ | $p_{uncorr}$ | | | |
| | | 0.421 | 0.723 | 25 | 0.333 | 0.025 | 0.059 | 4.53 | 4.07 | 0.000 | -30 | 34 | 4 |

*table shows 3 local maxima more than 8.0mm apart*

Height threshold: T = 2.70, p = 0.005 (0.807)
Extent threshold: k = 5 voxels, p = 0.686 (0.676)
Expected voxels per cluster, <k> = 28.776
Expected number of clusters, <c> = 1.13
FWEp: 4.265, FDRp: Inf, FWEc: Inf, FDRc: Inf

Degrees of freedom = [1.0, 42.0]
FWHM = 10.8 10.7 10.7 mm mm mm; 5.4 5.4 5.3 {vox[illegible]
Volume: 30208 = 3776 voxels = 20.5 resels
Voxel size: 2.0 2.0 2.0 mm mm mm; (resel = 155.15 v[illegible]

**4.2 Supplementary Figure S2 | Cortical activation profile for intermediate complexity staging ([na] > [ta]).** Statistical parametric map (SPM) identifying categorical planning core within the left IFG/fOp network (L IFG/fOp; BA 44/45)**.** Localized peak at MNI [–30, 34, 4] ($z = 4.07$; $p_{peak\text{-}\mathrm{FWE}} = 0.025$; effective smoothness FWHM = 10.8, 10.7, 10.7 mm). Crucially, this activation shares an identical stereotaxic peak with the maximum complexity contrast (Supplementary Fig. S3), demonstrating a convergent node that differentially scales its volume from $k = 25$ voxels for [na] > [ta] up to $k = 100$ voxels for [na] > [da].

**Nanana > Dadada, EXEC, n=43, Maske Broca**

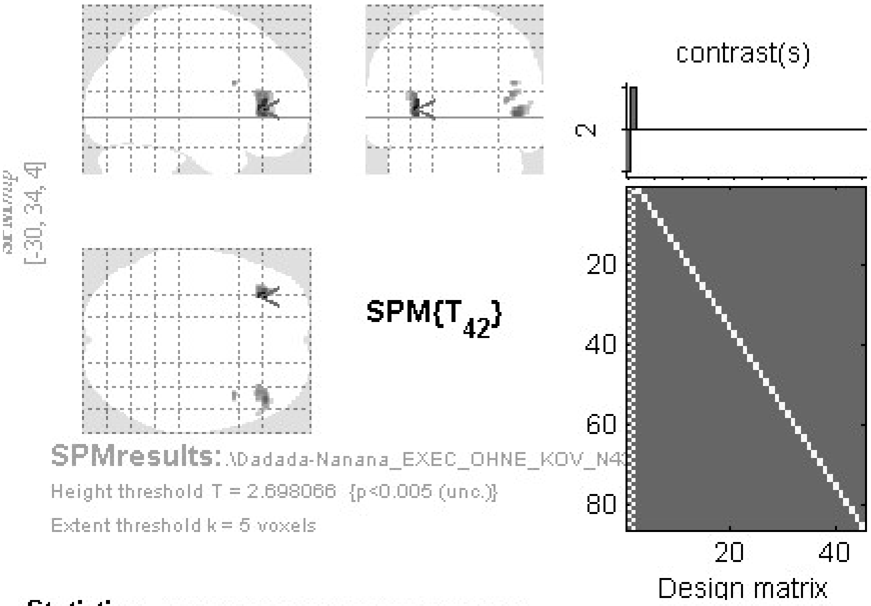


**Statistics:** *p-values adjusted for search volume*

| set-level | | cluster-level | | | | peak-level | | | | | mm | mm | mm |
|---|---|---|---|---|---|---|---|---|---|---|---|---|---|
| $p$ | $c$ | $p_{FWE-corr}$ | $q_{FDR-corr}$ | $k_E$ | $p_{uncorr}$ | $p_{FWE-corr}$ | $q_{FDR-corr}$ | $T$ | $(Z_{\equiv})$ | $p_{uncorr}$ | | | |
| 0.028 | 4 | 0.097 | 0.082 | 100 | 0.061 | 0.008 | 0.103 | 4.97 | 4.39 | 0.000 | -30 | 34 | 4 |
| | | | | | | 0.292 | 0.328 | 3.48 | 3.24 | 0.001 | -34 | 32 | 14 |
| | | 0.164 | 1.000 | 71 | 0.109 | 0.178 | 0.254 | 3.72 | 3.44 | 0.000 | 44 | 36 | 0 |
| | | | | | | 0.758 | 1.000 | 2.78 | 2.65 | 0.004 | 56 | 30 | 8 |
| | | 0.292 | 1.000 | 42 | 0.209 | 0.356 | 0.367 | 3.37 | 3.15 | 0.001 | 40 | 32 | 14 |
| | | 0.643 | 1.000 | 7 | 0.623 | 0.409 | 0.411 | 3.28 | 3.08 | 0.001 | 42 | 12 | 24 |

*table shows 3 local maxima more than 8.0mm apart*

Height threshold: T = 2.70, p = 0.005 (0.809)
Extent threshold: k = 5 voxels, p = 0.685 (0.678)
Expected voxels per cluster, <k> = 28.541
Expected number of clusters, <c> = 1.13
FWEp: 4.267, FDRp: Inf, FWEc: Inf, FDRc: Inf

Degrees of freedom = [1.0, 42.0]
FWHM = 10.8 10.7 10.6 mm mm mm; 5.4 5.4 5.3 {vox[illegible]
Volume: 30208 = 3776 voxels = 20.7 resels
Voxel size: 2.0 2.0 2.0 mm mm mm; (resel = 153.88 v[illegible]

##### 4.3 Supplementary Figure S3 | Cortical magnitude of maximum structural planning ([na] > [da]).

SPM demonstrating an invariant cortical staging area within the functional L IFG/fOp network for human speech gestural assembly. Peak at MNI [–30, 34, 4] reaches $z = 4.39$ ($p_{peak\text{-FWE}} = 0.008$; effective FWHM = 10.8, 10.7, 10.6 mm; $k = 100$ voxels). This precise stereotaxic convergence across both distinct sub-threshold channels—expanding from $k = 25$ voxels under intermediate contrast (Supplementary Fig. S2) to $k = 100$ voxels here—provides empirical validation for the systematic task-dependent scaling of this pre-motor framework.

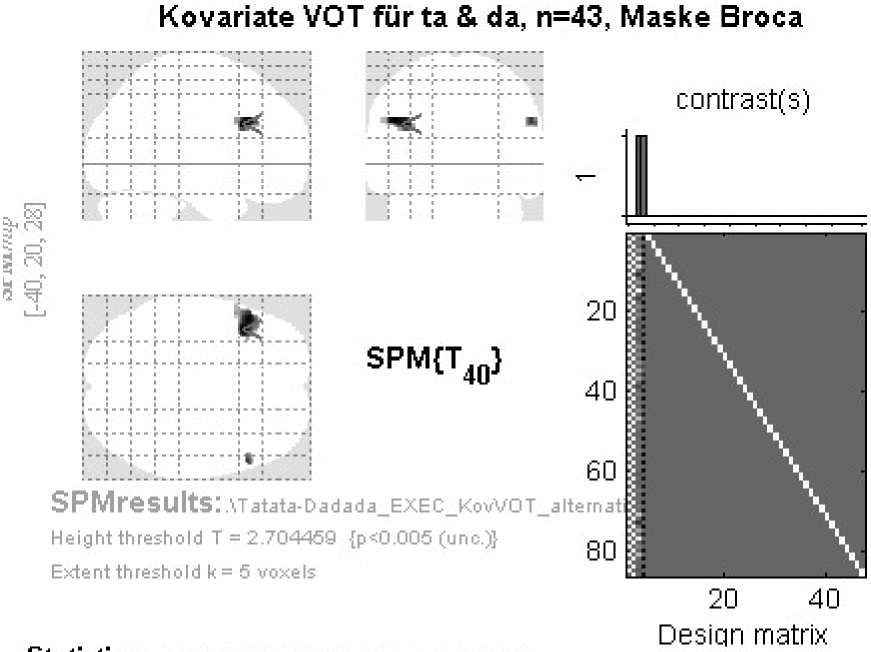


**Statistics:** *p-values adjusted for search volume*

| set-level | | cluster-level | | | | peak-level | | | | | mm | mm | mm |
|---|---|---|---|---|---|---|---|---|---|---|---|---|---|
| $p$ | $c$ | $p_{FWE-corr}$ | $q_{FDR-corr}$ | $k_E$ | $p_{uncorr}$ | $p_{FWE-corr}$ | $q_{FDR-corr}$ | $T$ | $(Z_{\equiv})$ | $p_{uncorr}$ | | | |
| 0.292 | 2 | 0.033 | 0.095 | 179 | 0.022 | 0.067 | 0.161 | 4.14 | 3.75 | 0.000 | -40 | 20 | 28 |
| | | | | | | 0.076 | 0.161 | 4.09 | 3.71 | 0.000 | -48 | 22 | 30 |
| | | | | | | 0.570 | 1.000 | 3.02 | 2.85 | 0.002 | -52 | 14 | 30 |
| | | 0.412 | 1.000 | 26 | 0.347 | 0.220 | 0.263 | 3.60 | 3.33 | 0.000 | 56 | 22 | 30 |

*table shows 3 local maxima more than 8.0mm apart*

Height threshold: T = 2.70, p = 0.005 (0.784)
Extent threshold: k = 5 voxels, p = 0.703 (0.659)
Expected voxels per cluster, <k> = 31.733
Expected number of clusters, <c> = 1.08
FWEp: 4.258, FDRp: Inf, FWEc: Inf, FDRc: Inf

Degrees of freedom = [1.0, 40.0]
FWHM = 11.2 11.1 11.0 mm mm mm; 5.6 5.6 5.5 {vox[illegible]
Volume: 30208 = 3776 voxels = 18.5 resels
Voxel size: 2.0 2.0 2.0 mm mm mm; (resel = 172.15 v[illegible]

#### 4.4 Supplementary Figure S4 | Cortical scaling function and bilateral network profiles for articulatory effort.

SPM mapping neural correlates of real-time articulatory effort covarying with VOT as a parametric covariate (contrast vector [0 1]). Left IFG core cluster at MNI [–40, 20, 28] ($z = 3.75$; $k = 179$) with sub-maxima at MNI [–48, 22, 30] ($z = 3.71$) and MNI [–52, 14, 30] ($z = 2.85$).

Contralateral right-hemispheric satellite cluster at MNI [56, 22, 30] ($z = 3.33$; $k = 26$). Thresholded at $t = 2.704459$, df = [1.0, 40.0], FWHM = 11.2, 11.1, 11.0 mm, cluster-level significance $p_{\text{cluster-FWE}} = 0.033$ for the left-hemispheric main core.

### tatata > dadada, INIT, n=43 (masked [incl.] by MaskeClaustrum.img)

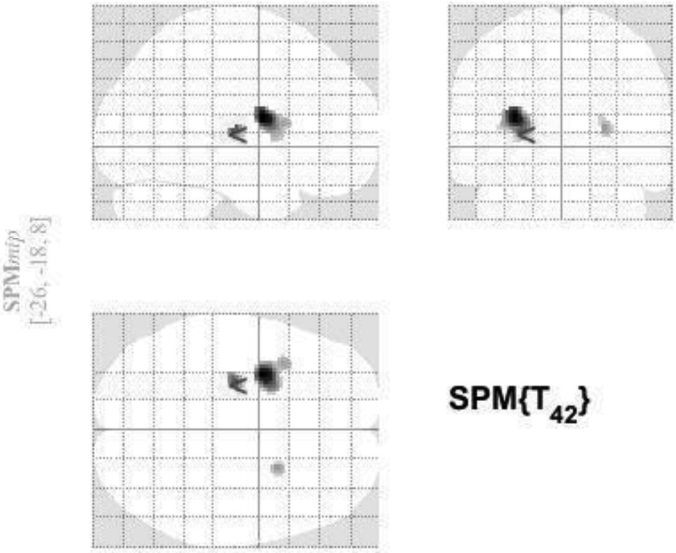


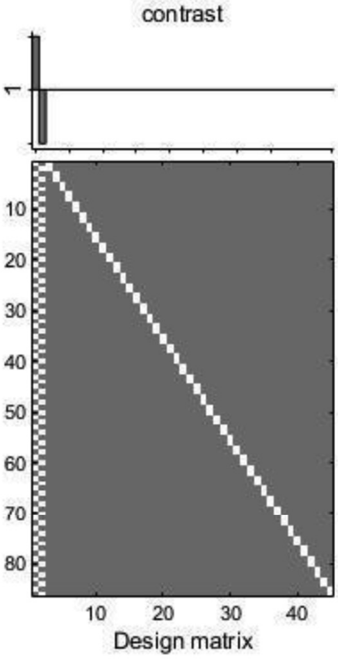


**SPMresults:** ..ata-Dadada_INIT_OHNE_KOV_N43

Height threshold $T = 2.698066$ {$p<0.005$ (unc.)}

Extent threshold $k = 20$ voxels

#### Statistics: *p-values adjusted for search volume*

| set-level | | cluster-level | | | | peak-level | | | | | mm mm mm | | |
|---|---|---|---|---|---|---|---|---|---|---|---|---|---|
| $p$ | $c$ | $p_{FWE-corr}$ | $q_{FDR-corr}$ | $k_E$ | $p_{uncorr}$ | $p_{FWE-corr}$ | $q_{FDR-corr}$ | $T$ | $(Z_E)$ | $p_{uncorr}$ | | | |
| **1.000** | **3** | **0.148** | **0.139** | **290** | **0.005** | **0.007** | **0.022** | **6.20** | **5.19** | **0.000** | **-30** | **0** | **16** |
| | | | | | | 1.000 | 0.905 | 3.39 | 3.17 | 0.001 | -36 | 12 | 12 |
| | | **1.000** | **0.739** | **37** | **0.260** | **0.561** | **0.634** | **4.46** | **4.01** | **0.000** | **-26** | **-18** | **8** |
| | | **1.000** | **0.768** | **31** | **0.302** | **0.999** | **0.905** | **3.52** | **3.27** | **0.001** | **24** | **8** | **10** |

*table shows 3 local maxima more than 8.0mm apart*

Height threshold: $T = 2.70$, $p = 0.005$ (1.000)
Extent threshold: $k = 20$ voxels, $p = 0.409$ (1.000)
Expected voxels per cluster, $<k> = 31.465$
Expected number of clusters, $<c> = 13.29$
FWEp: 5.500, FDRp: 6.197, FWEc: Inf, FDRc: Inf

Degrees of freedom = [1.0, 42.0]
FWHM = 11.2 11.1 10.9 mm mm mm; 5.6 5.6 5.4 {voxels}
Volume: 1344712 = 168089 voxels = 913.0 resels
Voxel size: 2.0 2.0 2.0 mm mm mm; (resel = 169.65 voxels)

#### 4.5 Supplementary Figure S5 | Subcortical functional profile and integrated cluster topographies for speech initiation ([ta] > [da]).

SPM identifying subcortical assembly complex within the PCI nexus during silent preparation. Left dorsal putamen core cluster at MNI [–30, 0, 16] ($z = 5.19$; $k = 290$; peak-level $p_{peak\text{-}\mathrm{FWE}} = 0.007$) with left anterior insula sub-maximum at MNI [–36, 12, 12] ($z = 3.17$). Left postero-dorsal claustrum satellite cluster at MNI [–26, –18, 8] ($z = 4.01$; $k = 37$). Right anterior putamen cluster at MNI [24, 8, 10] ($z = 3.27$; $k = 31$). Thresholded at $t = 2.698066$, $k = 20$, df = [1.0, 42.0], FWHM = 11.2, 11.1, 10.9 mm. Search volume 913.0 resels / 168,089 voxels via comprehensive periclaustral ROI.

**Tatata > Dadada, EXEX, n=43, Maske Claustrum**

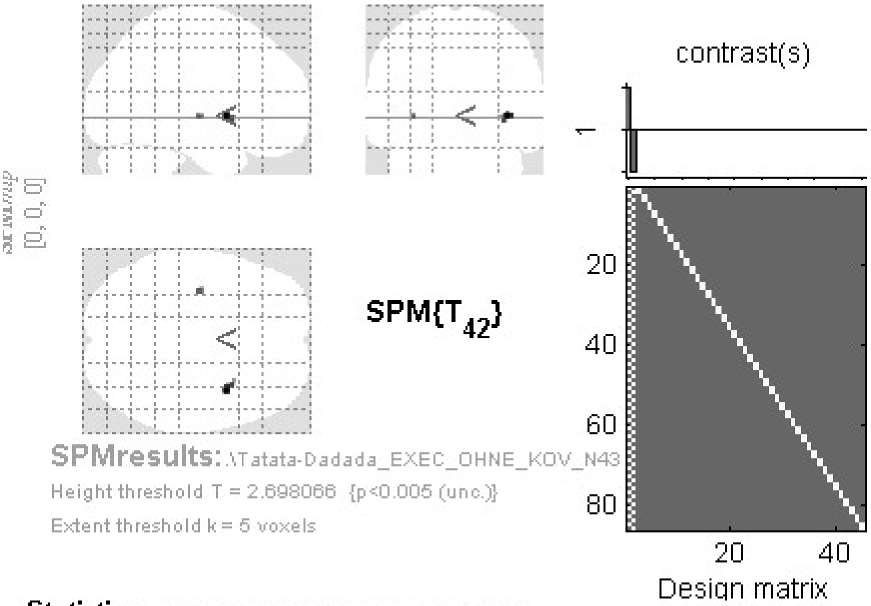


**Statistics:** *p-values adjusted for search volume*

| set-level | | cluster-level | | | | peak-level | | | | | mm mm mm | | |
| --- | --- | --- | --- | --- | --- | --- | --- | --- | --- | --- | --- | --- | --- |
| $p$ | $c$ | $p_{FWE-corr}$ | $q_{FDR-corr}$ | $k_E$ | $p_{uncorr}$ | $p_{FWE-corr}$ | $q_{FDR-corr}$ | $T$ | $(Z_{\equiv})$ | $p_{uncorr}$ | | | |
| 0.242 | 2 | 0.380 | 0.703 | 25 | 0.358 | 0.347 | 0.590 | 3.29 | 3.08 | 0.001 | 38 | 6 | 0 |
| | | 0.577 | 0.703 | 7 | 0.644 | 0.550 | 0.711 | 2.98 | 2.82 | 0.002 | -34 | -14 | -2 |

*table shows 3 local maxima more than 8.0mm apart*

Height threshold: T = 2.70, p = 0.005 (0.737)
Extent threshold: k = 5 voxels, p = 0.703 (0.609)
Expected voxels per cluster, <k> = 31.861
Expected number of clusters, <c> = 0.94
FWEp: 4.191, FDRp: Inf, FWEc: Inf, FDRc: Inf

Degrees of freedom = [1.0, 42.0]
FWHM = 11.2 11.1 11.0 mm mm mm; 5.6 5.6 5.5 {vox[illegible]
Volume: 34000 = 4250 voxels = 18.2 resels
Voxel size: 2.0 2.0 2.0 mm mm mm; (resel = 171.78 v[illegible]

#### 4.6 Supplementary Figure S6 | Execution-phase activation in the right anterior insula and left posterior putamen ([ta] > [da]).

SPM showing execution-phase activation clusters in the right anterior insula (MNI [38, 6, 0]; $z = 3.08$; $k = 25$) and the left posterior putamen (MNI [–34, –14, –2]; $z = 2.82$; $k = 7$) within the independent focal periclaustral ROI search space. Thresholded at $t = 2.698066$ ($p_{unc} < 0.005$), $k = 5$, df = [1.0, 42.0], FWHM = 11.2, 11.1, 11.0 mm. Search volume 18.2 resels / 4,250 voxels (34,000 $mm^3$) via independent focal periclaustral ROI (centered on the claustrum ribbon and its immediate putaminal–insular borders)**.**

**Tatata > Dadada, EXEX, n=43**

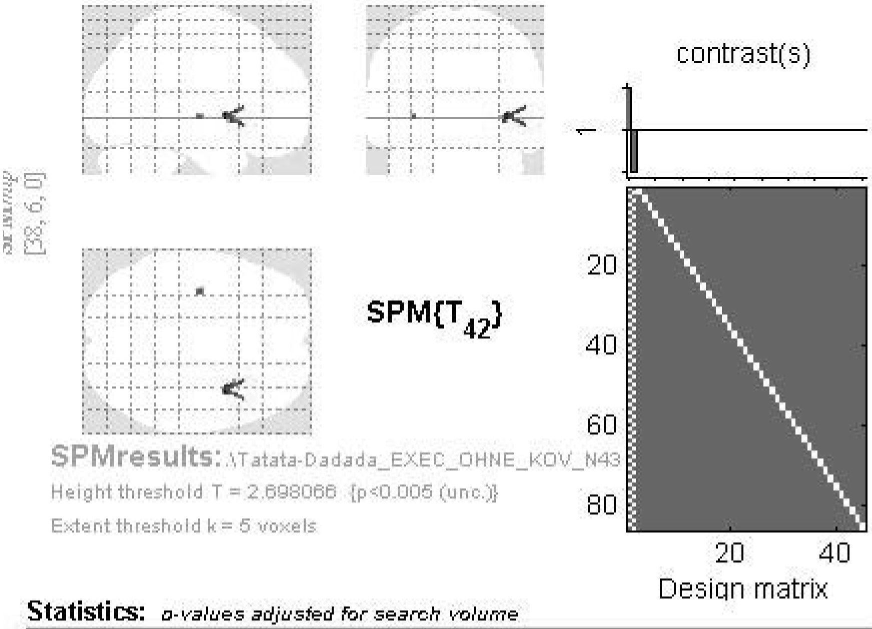



**Statistics:** *p-values adjusted for search volume*

| set-level | | cluster-level | | | | peak-level | | | | | mm mm mm | | |
|---|---|---|---|---|---|---|---|---|---|---|---|---|---|
| $p$ | $c$ | | | | | $p_{FWE-corr}$ | $q_{FDR-corr}$ | $T$ | $(Z_{\equiv})$ | $p_{uncorr}$ | | | |
| | | 0.380 | 0.703 | 25 | 0.358 | 0.347 | 0.590 | 3.29 | 3.08 | 0.001 | 38 | 6 | 0 |
| | | | | | | 0.503 | 0.711 | 3.04 | 2.88 | 0.002 | 34 | 10 | -4 |

*table shows 16 local maxima more than 4.0mm apart*

Height threshold: T = 2.70, p = 0.005 (0.737)
Extent threshold: k = 5 voxels, p = 0.703 (0.609)
Expected voxels per cluster, <k> = 31.861
Expected number of clusters, <c> = 0.94
FWEp: 4.191, FDRp: Inf, FWEc: Inf, FDRc: Inf

Degrees of freedom = [1.0, 42.0]
FWHM = 11.2 11.1 11.0 mm mm mm; 5.6 5.6 5.5 {vox[illegible]
Volume: 34000 = 4250 voxels = 18.2 resels
Voxel size: 2.0 2.0 2.0 mm mm mm; (resel = 171.78 v[illegible]

#### 4.7 Supplementary Figure S7 | Execution monitoring hub and right-hemispheric circuit architecture ([ta] > [da] EXEC).

SPM isolating automated execution monitoring phase within right-hemispheric PCI complex. Right anterior insula peak at MNI [38, 6, 0] ($z = 3.08$) and right ventral claustrum sub-maximum at MNI [34, 10, –4] ($z = 2.88$) unified within a single cluster ($k = 25$). Thresholded at $t = 2.698066$ ($p_{\text{unc}} < 0.005$), $k = 5$, df = [1.0, 42.0], FWHM = 11.2, 11.1, 11.0 mm. Search volume 18.2 resels / 4,250 voxels via independent focal periclaustral ROI (centered on the claustrum ribbon and its immediate putaminal–insular borders)**.**

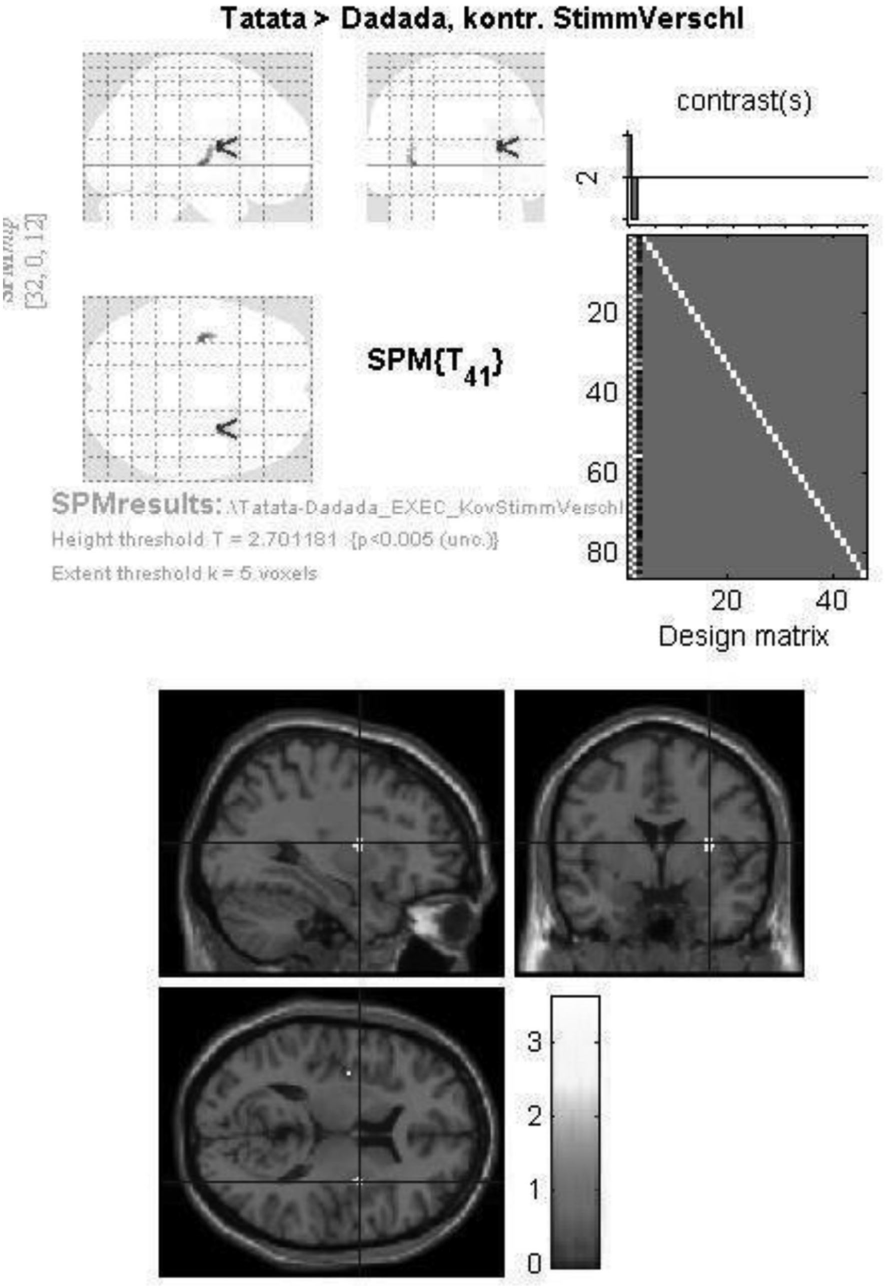


**4.8 Supplementary Figure S8a | Anatomical localization of the subcortical residue under stop-closure voicing (SCV) control.**

High-resolution $T_1$-weighted anatomical orthogonal sections (focused on $z = 12$) showing a focal activation cluster localized within the dorsal ribbon of the right claustrum at MNI [32, 0, 12]. Generated by $SPM\{T_{41}\}$

engine, thresholded at $t = 2.701181$ ($p_{\textbf{unc}} < 0.005$), $k = 5$, df = [1.0, 41.0].

### > Dadada, kontr. StimmVerschl (masked [incl.] by MaskeClaustru[illegible]

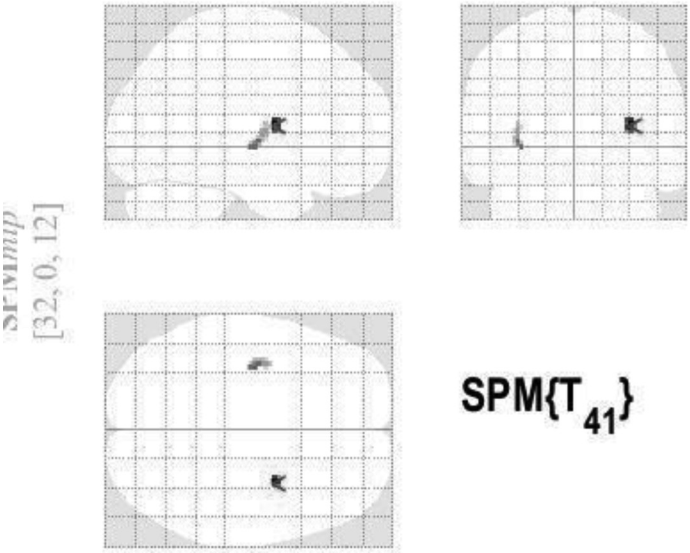



**$SPM\{T_{41}\}$**

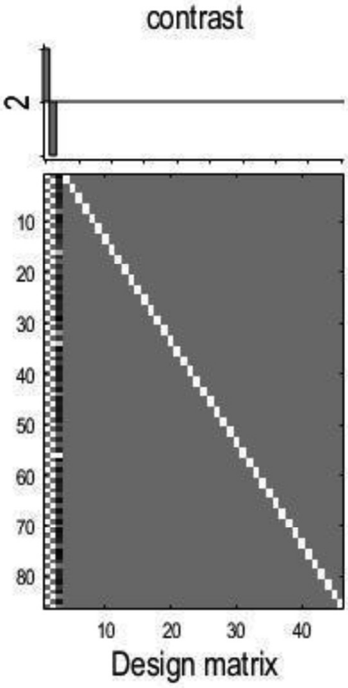



**SPMresults:** Dadada_EXEC_KovStimmVerschl
Height threshold T = 2.701181 {p<0.005 (unc.)}
Extent threshold k = 5 voxels

#### Statistics: *p-values adjusted for search volume*

| set-level | | cluster-level | | | | peak-level | | | | | mm mm mm | | |
|---|---|---|---|---|---|---|---|---|---|---|---|---|---|
| $p$ | $c$ | $p_{\text{FWE-corr}}$ | $q_{\text{FDR-corr}}$ | $k_E$ | $p_{\text{uncorr}}$ | $p_{\text{FWE-corr}}$ | $q_{\text{FDR-corr}}$ | $T$ | $(Z_E)$ | $p_{\text{uncorr}}$ | | | |
| 1.000 | 2 | 1.000 | 0.887 | 20 | 0.414 | 0.997 | 0.977 | 3.62 | 3.35 | 0.000 | 32 | 0 | 12 |
| | | 1.000 | 0.887 | 26 | 0.349 | 1.000 | 0.977 | 3.09 | 2.92 | 0.002 | -36 | -10 | 2 |

*table shows 3 local maxima more than 8.0mm apart*

Height threshold: T = 2.70, p = 0.005 (1.000)
Extent threshold: k = 5 voxels, p = 0.705 (1.000)
Expected voxels per cluster, <k> = 32.065
Expected number of clusters, <c> = 22.49
FWEp: 5.517, FDRp: Inf, FWEc: Inf, FDRc: Inf

Degrees of freedom = [1.0, 41.0]
FWHM = 11.2 11.2 11.1 mm mm mm; 5.6 5.6 5.5 {voxels}
Volume: 1344712 = 168089 voxels = 893.2 resels
Voxel size: 2.0 2.0 2.0 mm mm mm; (resel = 173.40 voxels)

#### 4.9 Supplementary Figure S8b | Statistical parametric mapping output table of the subcortical residue under stop-closure voicing (SCV) control.

SPM parameter volume output table after statistical extraction of force variance. Right dorsal claustrum peak magnitude reaches $z = 3.35$ ($t = 3.62$; $p_{\text{unc}} = 0.000$) localized at MNI [32, 0, 12] with a cluster size of exactly $k = 20$ voxels. Computed at df = [1.0, 41.0] ($n = 43$), height threshold $t = 2.701181$, extent threshold $k = 5$ voxels. Expected cluster size at $\langle k \rangle = 32.065$, FWHM = 11.2, 11.2, 11.1 mm. Search volume 893.2 resels / 168,089 voxels via comprehensive periclaustral ROI**.**

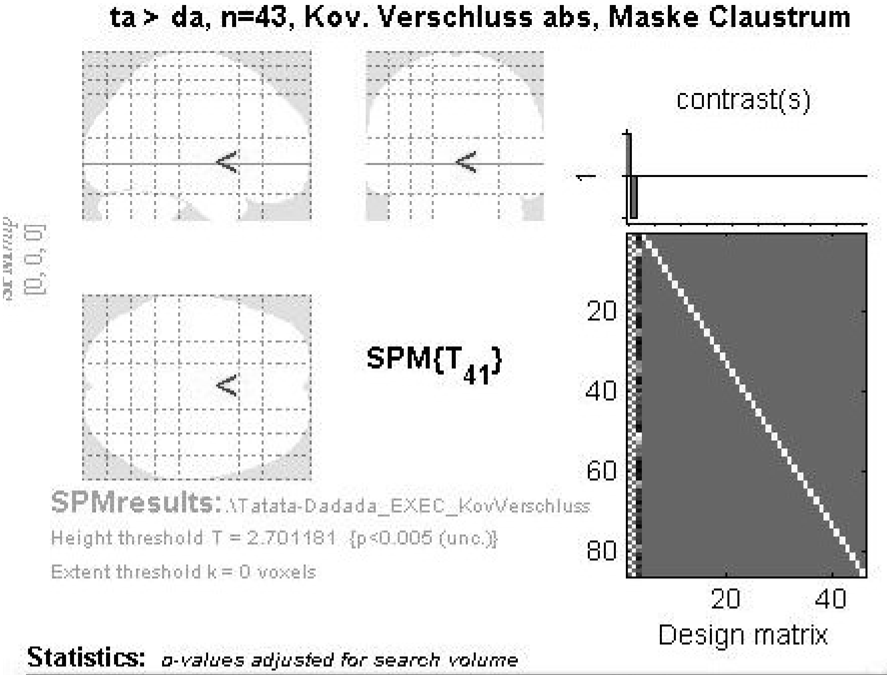



**Statistics:** *p-values adjusted for search volume*

| set-level | | cluster-level | | | | peak-level | | | | | mm mm mm |
| --- | --- | --- | --- | --- | --- | --- | --- | --- | --- | --- | --- |
| $p$ | $c$ | $p_{FWE-corr}$ | $q_{FDR-corr}$ | $k_E$ | $p_{uncorr}$ | $p_{FWE-corr}$ | $q_{FDR-corr}$ | $T$ | $(Z_{\equiv})$ | $p_{uncorr}$ | |

***no suprathreshold clusters***

*table shows 3 local maxima more than 8.0mm apart*

Height threshold: T = 2.70, p = 0.005 (0.736)
Extent threshold: k = 0 voxels, p = 1.000 (0.736)
Expected voxels per cluster, <k> = 31.923
Expected number of clusters, <c> = 1.33
FWEp: 4.202, FDRp: Inf, FWEc: Inf, FDRc: Inf

Degrees of freedom = [1.0, 41.0]
FWHM = 11.2 11.2 11.0 mm mm mm; 5.6 5.6 5.5 {vox[illegible]
Volume: 34000 = 4250 voxels = 18.1 resels
Voxel size: 2.0 2.0 2.0 mm mm mm; (resel = 172.63 v[illegible]

#### 4.10 Supplementary Figure S9 | Functional contingency testing: signal dissolution under stop-closure control.

SPM parameter volume output table confirming complete absence of suprathreshold clusters ($k = 0$ voxels) within the independent focal periclaustral ROI after neutralizing absolute stop-closure duration as a parametric covariate. Computed at df = [1.0, 41.0] ($n = 43$), height threshold $t =$

2.701181 ($p_{\textbf{unc}} < 0.005$), extent threshold $k = 0$ voxels. FWHM = 11.2, 11.2, 11.0 mm. Search volume 18.1 resels / 4,250 voxels via independent focal periclaustral ROI. Expected random cluster size specified at $\langle k \rangle = 31.923$.

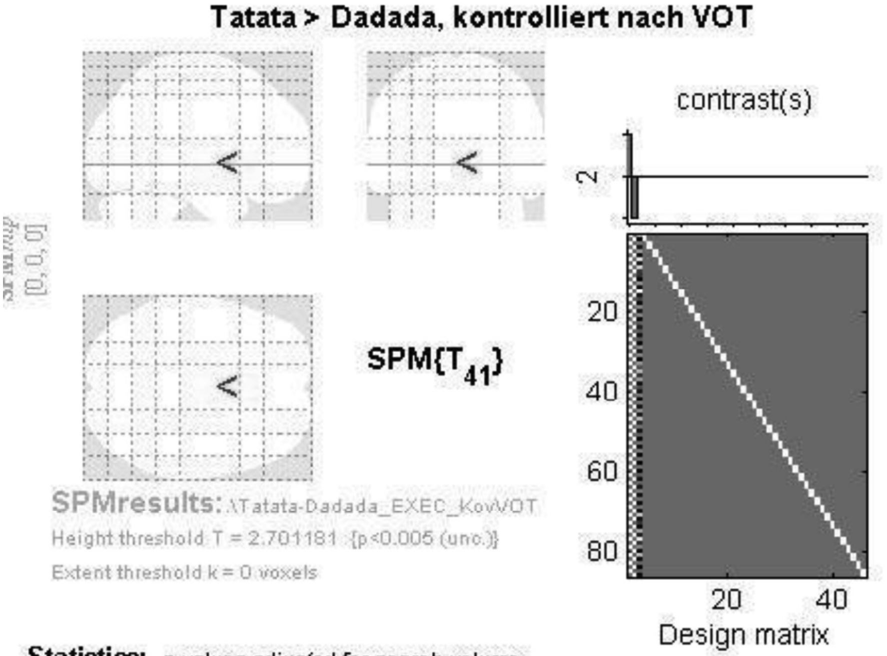


**Statistics:** *p-values adjusted for search volume*

| set-level | | cluster-level | | | | peak-level | | | | | mm mm mm |
| --- | --- | --- | --- | --- | --- | --- | --- | --- | --- | --- | --- |
| $p$ | $c$ | $p_{FWE-corr}$ | $q_{FDR-corr}$ | $k_E$ | $p_{uncorr}$ | $p_{FWE-corr}$ | $q_{FDR-corr}$ | $T$ | $(Z_{\equiv})$ | $p_{uncorr}$ | |

***no suprathreshold clusters***

*table shows 3 local maxima more than 8.0mm apart*

| | |
| --- | --- |
| Height threshold: T = 2.70, p = 0.005 (0.738) | Degrees of freedom = [1.0, 41.0] |
| Extent threshold: k = 0 voxels, p = 1.000 (0.738) | FWHM = 11.2 11.1 11.0 mm mm mm; 5.6 5.6 5.5 {vox[illegible] |
| Expected voxels per cluster, <k> = 31.757 | Volume: 34000 = 4250 voxels = 18.2 resels |
| Expected number of clusters, <c> = 1.34 | Voxel size: 2.0 2.0 2.0 mm mm mm; (resel = 171.74 v[illegible] |
| FWEp: 4.203, FDRp: Inf, FWEc: Inf, FDRc: Inf | |

#### 4.11 Supplementary Figure S10 | Functional contingency testing: signal dissolution under VOT control.

SPM output table confirming complete collapse of subcortical signal ($k = 0$ voxels) within the independent focal periclaustral ROI after controlling for voice onset time (VOT). Computed at df = [1.0, 41.0] ($n = 43$), height threshold $t = 2.701181$ ($p_{\text{unc}} < 0.005$), extent threshold $k = 0$ voxels. FWHM = 11.2, 11.1, 11.0 mm. Search volume 18.2 resels / 4,250 voxels via independent focal periclaustral ROI. Expected cluster size $\langle k \rangle = 31.757$.

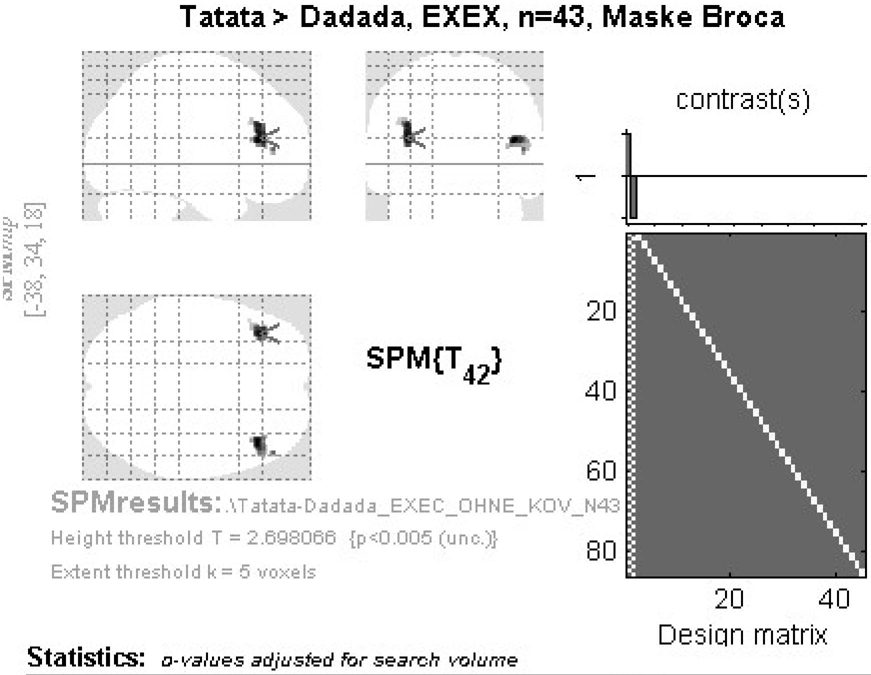



**Statistics:** *p-values adjusted for search volume*

| set-level | | cluster-level | | | | peak-level | | | | | mm | mm | mm |
|---|---|---|---|---|---|---|---|---|---|---|---|---|---|
| $p$ | $c$ | $p_{FWE-corr}$ | $q_{FDR-corr}$ | $k_E$ | $p_{uncorr}$ | $p_{FWE-corr}$ | $q_{FDR-corr}$ | $T$ | $(Z_{\equiv})$ | $p_{uncorr}$ | | | |
| 0.094 | 3 | 0.173 | 0.149 | 72 | 0.125 | 0.213 | 0.452 | 3.60 | 3.34 | 0.000 | 44 | 30 | 16 |
| | | | | | | 0.711 | 1.000 | 2.81 | 2.68 | 0.004 | 38 | 36 | 10 |
| | | 0.119 | 0.149 | 94 | 0.083 | 0.213 | 0.452 | 3.60 | 3.34 | 0.000 | -38 | 34 | 18 |
| | | | | | | 0.303 | 0.452 | 3.42 | 3.19 | 0.001 | -38 | 32 | 26 |
| | | 0.658 | 1.000 | 5 | 0.703 | 0.513 | 0.545 | 3.09 | 2.92 | 0.002 | 50 | 42 | 8 |

*table shows 3 local maxima more than 8.0mm apart*

Height threshold: T = 2.70, p = 0.005 (0.783)
Extent threshold: k = 5 voxels, p = 0.703 (0.658)
Expected voxels per cluster, <k> = 31.861
Expected number of clusters, <c> = 1.07
FWEp: 4.233, FDRp: Inf, FWEc: Inf, FDRc: Inf

Degrees of freedom = [1.0, 42.0]
FWHM = 11.2 11.1 11.0 mm mm mm; 5.6 5.6 5.5 {vox[illegible]
Volume: 30208 = 3776 voxels = 18.6 resels
Voxel size: 2.0 2.0 2.0 mm mm mm; (resel = 171.78 v[illegible]

#### 4.12 Supplementary Figure S11 | Categorical planning signatures: bilateral IFG recruitment under execution control.

SPM for categorical [ta] > [da] execution contrast ($n = 43$) utilizing structural Broca's area mask, reflecting the categorical planning component during active production. Left hemisphere peak at MNI [–38, 34, 18] ($k = 94$ voxels; $t = 3.60$; $z = 3.34$); right hemisphere peak at MNI [44, 30,

16] ($k$ = 72 voxels; $t$ = 3.60; $z$ = 3.34), alongside a right-hemispheric satellite cluster at MNI [50, 42, 8] ($k$ = 5 voxels; $t$ = 3.09; $z$ = 2.92). Height threshold $t$ = 2.698066 ($p_{unc} < 0.005$), df = [1.0, 42.0], FWHM = 11.2, 11.1, 11.0 mm. Search volume 18.6 resels / 3,776 voxels via independent Broca ROI mask.
